# Electrotonic structure and synapse arrangement across *Drosophila* visual neurons

**DOI:** 10.64898/2026.12.16.774666

**Authors:** Arie Matsliah, Alexander Borst

## Abstract

Circuit models built from connectomes usually treat a neuron as one unit. Whether this is justified depends on how far a locally elicited voltage spreads through the neuron, and on how far its output synapses lie from its input synapses. We measure the first by the compartmentalization of a passive cable model, a value between 0 (compact) and 1. We measure the second by a mixing length, the distance along the arbor within which inputs and outputs are mixed nearly as in the whole cell.

We measured both in 228 cell types intrinsic to the optic lobe of *Drosophila* and in the tangential cells of the lobula plate, using the FlyWire connectome. Columnar neurons are typically compact, and across cell types compartmentalization grows with cable length. Giant neurons follow two designs. Amacrine-like cells such as CT1 have up to about 100 millimeters of thin neurite, are highly compartmentalized, and have mixing lengths of 1.6 to 13 µm. The tangential HS- and VS-cells are short, thick and compact, with mixing lengths of 251 to 376 µm. The two designs remain distinct for membrane resistances from 1 to 80 kΩ cm². Where recordings exist, cell types with local signals are typically more compartmentalized and have shorter mixing lengths than those that pool. For the 14 amacrine-like giants without recordings, the model predicts local processing. A voltage change at one of their synapses falls below 1/e of its amplitude beyond about 56 to 88 µm of cable.

By a lenient criterion, 18% of the 228 types need more than one node in a network model at our default membrane resistance (20 kΩ cm²), and about half at 4 kΩ cm². The passive model of any reconstructed neuron runs on demand in FlyWire Codex (measures take seconds on skeletons of over 300,000 nodes).

## Introduction

Models of neural circuits that are built from connectomes usually treat each neuron as one isopotential unit that sums its inputs and sends one output signal to all of its postsynaptic target neurons (Lappalainen et al., 2024; Shiu et al., 2024; Seung, 2024a; Borst, 2025). Whether this is justified depends on several properties of the neuron: its size, its branching structure (tree topology), the diameter of its neurites, its specific membrane conductances, the distribution of its input and output synapses, and the distance between them.

To a first approximation, small neurons can be treated as point neurons. But even in the tiny fruit fly brain some large neurons have been shown to work as many independent units, whose parts receive, process and pass on signals with little interference from one another. An example is the CT1-cell, which has one instance in each optic lobe. It innervates every column of two neuropils, the medulla and the lobula (Shinomiya et al., 2015; 796 columns in the optic lobe studied here, Methods), and each of its terminals acts as an independent unit with its own receptive field (Meier and Borst, 2019). This resembles the dendrites of starburst amacrine cells in the mammalian retina (Euler et al., 2002). Examples of the opposite behavior are the tangential cells of the lobula plate that form the horizontal system (HS-cells) and the vertical system (VS-cells). Each of these cells collects motion signals from T4- and T5-cells (Maisak et al., 2013) with its large dendrites and responds to motion along its preferred direction over a large part of the visual field (Joesch et al., 2008; Schnell et al., 2010).

For most wide-field interneurons it is not known whether they pool signals, process their synaptic input locally or fall between the two extreme cases. Two properties of a cell should determine where it lies between them. The first is electrical, the electrotonic structure of the cell. The parts of a cell can hold different signals only if voltage does not spread freely through the arbor, and compartmental models of reconstructed cells show quantitatively how far it spreads (Rall, 1959; Zador et al., 1995; Meier and Borst, 2019; Hao et al., 2026). We call a cell electrically compact when it is isopotential, that is, when its parts share one voltage, and compartmentalized when they do not. Compartmentalization is a graded property, the degree to which the parts of a cell hold different voltages.

The second is anatomical, the arrangement of the synapses. A cell can process its inputs locally only if its outputs lie next to its inputs, whereas a cell whose output synapses all lie in one place can send only one signal, however compartmentalized its dendrite (after Seung, 2025). Connectomic studies measure this property with a segregation index (Schneider-Mizell et al., 2016; Bates et al., 2020), which describes the arbor as a whole. Because local processing depends on how close the outputs are to the inputs, we add a mixing length, the distance along the arbor within which the two are mixed nearly as in the whole cell. We call a cell polarized when its inputs lie apart from its outputs and intermingled when they lie side by side.

We hypothesize that a cell can process its inputs locally only if it is both compartmentalized and intermingled, and that cells that are compact or polarized pool them. Both properties are graded, so pooling and local processing are the two ends of a range. A cell may also pool at more than one spatial scale, over its whole arbor and within single branches (Seung, 2025).

We illustrate each property in an HS-cell and in CT1 (Figures 1 and 2) and show how the two combine (Figure 3A). We then measure both in the FlyWire connectome of a female brain (Zheng et al., 2018; Dorkenwald et al., 2024; Schlegel et al., 2024). The survey covers 228 cell types intrinsic to the optic lobe (Fischbach and Dittrich, 1989; Matsliah et al., 2024; Nern et al., 2025; Hoeller et al., 2026) and 31 giant cell types, 16 of which are lobula plate tangential cells that extend beyond the optic lobe. The giants come in two designs, one that resembles CT1 and by the hypothesis can process locally, and one that resembles the HS-cells and pools. Across the optic lobe cell types, cable length sets a baseline of compartmentalization, and for each amacrine-like giant the model gives the distance beyond which two sites of its arbor should carry different signals. We also ask how many nodes each cell type needs in a network model, and what this adds to the size of that model.

**Figure 1.**
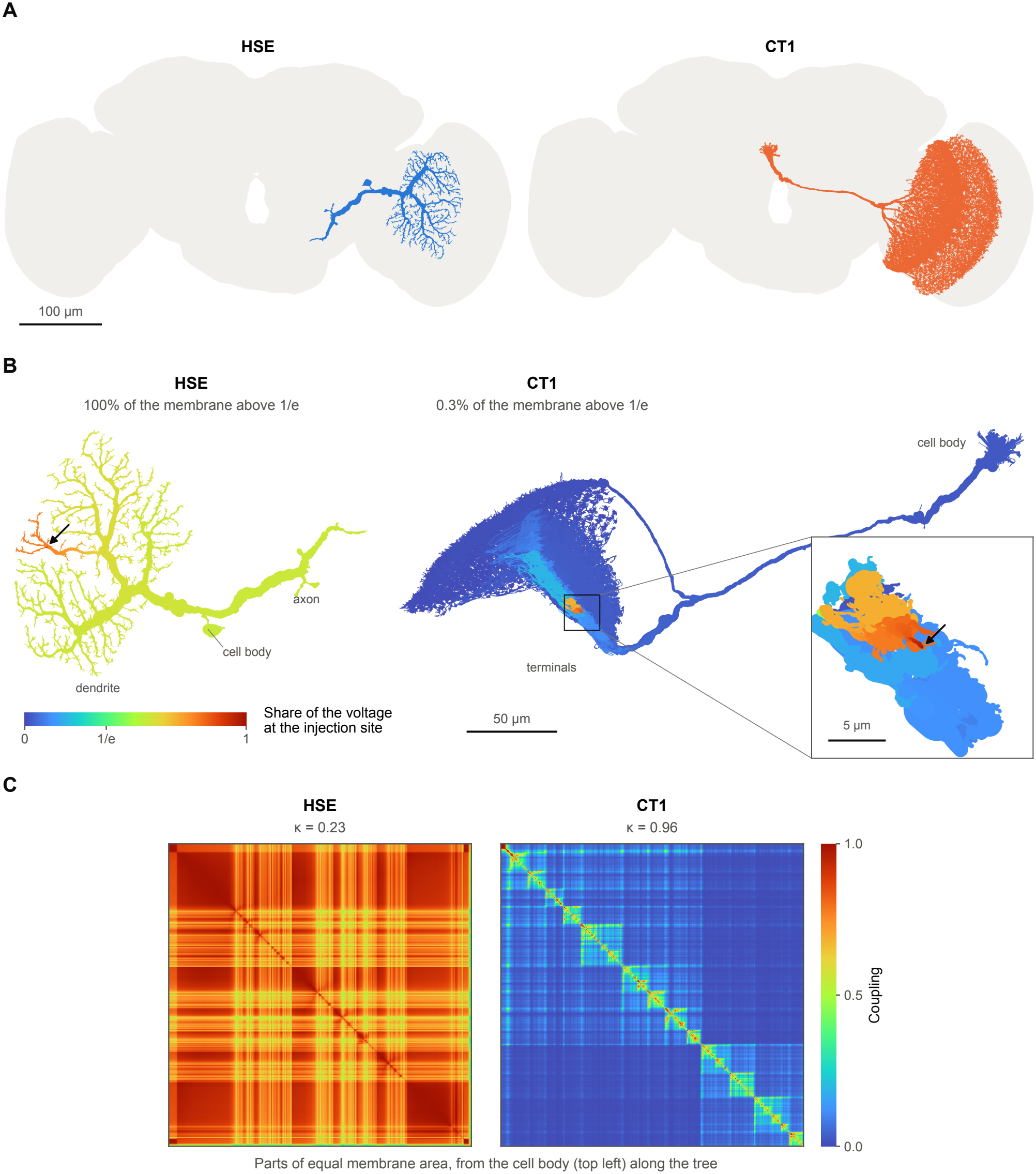
Electrical compartmentalization in two giant neurons. (A) One HSE-cell (blue) and one CT1-cell (orange) in the outline of the brain, seen from the front. In all panels the neurites are drawn at their true thickness (twice the radius of the skeleton nodes). (B) A steady current injected at one input synapse of each cell (arrow). Color shows the voltage at every point of the cell as a fraction of the voltage at the injection site. The color scale is that of the Neuron Biophysics page of FlyWire Codex (codex.flywire.ai) and runs from blue (0) to dark red (1), with a tick at 1/e. Under each name is the fraction of the membrane that keeps more than 1/e of that voltage. For every input synapse we took the mean voltage ratio to the output synapses of its cell, and the injection site is the input synapse with the median value. Each cell is shown in the plane of the two main axes of its skeleton, which differs from the frontal view of (A), and both cells are drawn at the same scale. Box and enlarged view: the part of the CT1-cell within 10 µm of the injection site. (C) Coupling between the parts of the same cells, on the color scale of (B). The coupling of two sites is the fraction of the voltage at one that arrives at the other (geometric mean of the two directions; 1, the two sites have the same voltage; 0, they are isolated). Each cell is divided into about 300 parts of equal membrane area. Rows and columns are these parts, ordered along the tree from the cell body (top left) so that every branch is contiguous, as in the coupling map of the Neuron Biophysics page. κ is the compartmentalization of the cell shown, one minus the mean coupling between a part and the rest of the cell. All values are computed on the whole skeleton. The map in (C) is drawn from the skeleton reduced to at most 3,000 nodes, as on the Neuron Biophysics page. All panels at the default membrane resistance.

**Figure 2.**
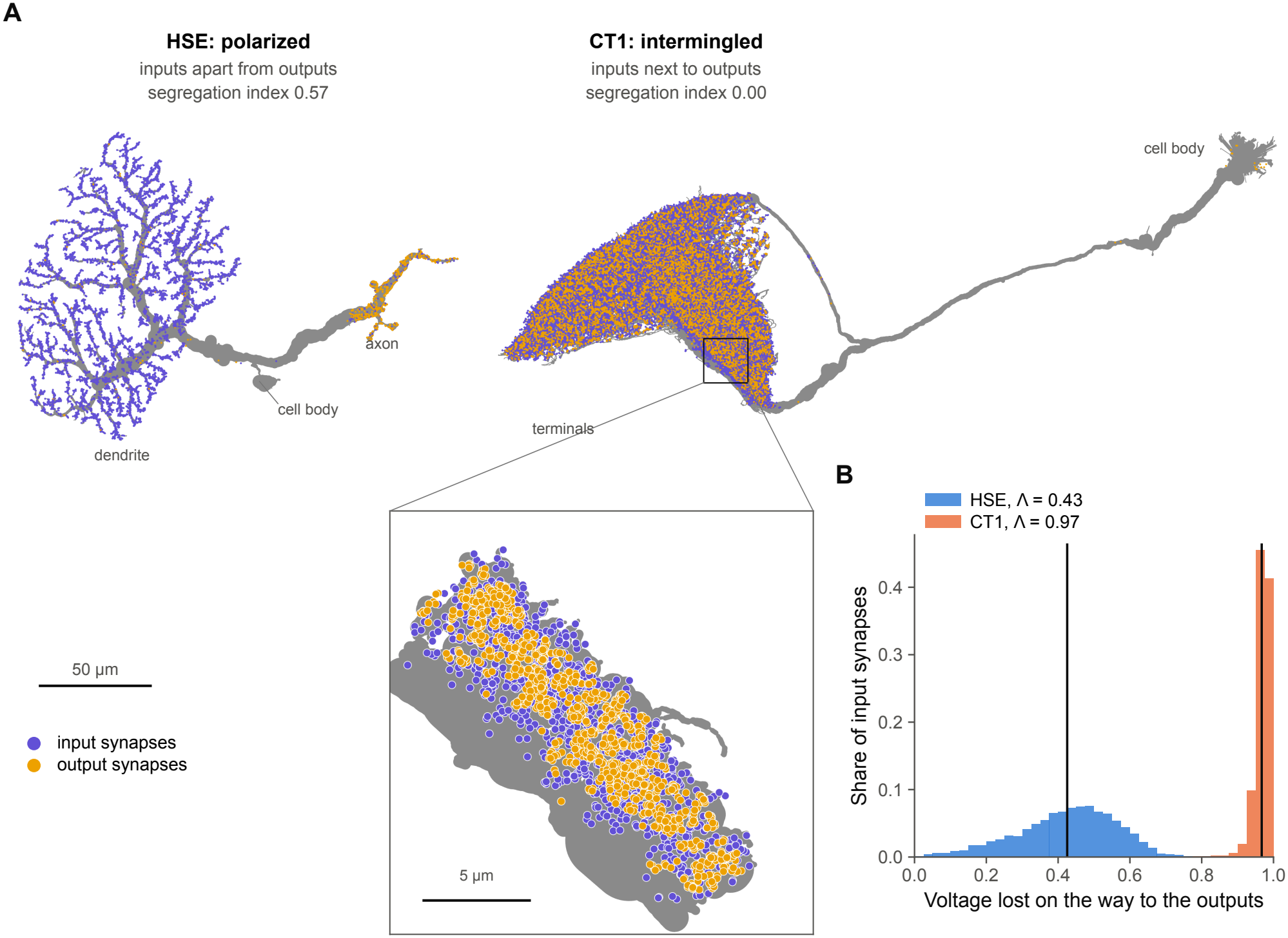
Where the input and output synapses lie. (A) The cells of Figure 1, in the view of Figure 1B and at the same scale, with their neurites (gray, at their true thickness), input synapses (violet) and output synapses (amber). All synapses used in the measures are shown, drawn in random order. Under each name is the segregation index of the cell. Box and enlarged view: the part of the CT1-cell within 10 µm of the injection site of Figure 1B, where individual input and output synapses lie side by side on the same branches. (B) Voltage loss of individual input synapses: for every input synapse, the fraction of its voltage that is lost on the way to the output synapses of the cell (mean over the output synapses). The histograms show the input synapses of each cell (blue, HSE; orange, CT1). Vertical lines mark the mean of each cell, its input–output loss Λ.

**Figure 3.**
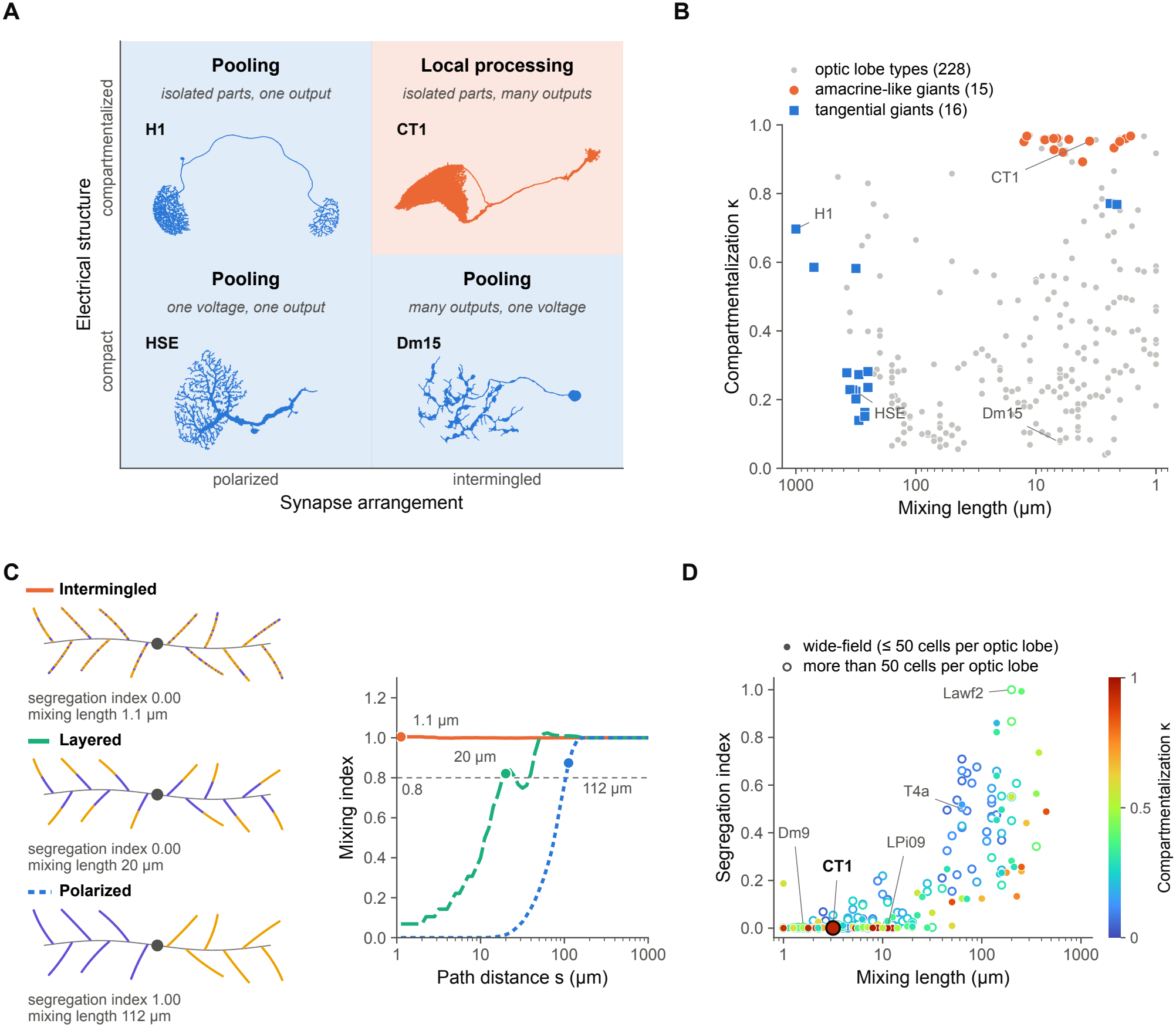
The hypothesis, the cell types in the plane of the two measures, and the mixing length. (A) The hypothesis. A cell can process locally only if it is electrically compartmentalized and its inputs and outputs are intermingled, whereas compact or polarized cells pool. Orange, local processing; blue, pooling. One example cell is drawn in each quadrant, each at its own scale: HSE and CT1, the cells of Figures 1 and 2, and one cell each of H1 and Dm15. (B) The electrical measure against the anatomical one: compartmentalization κ against the mixing length for the 228 types of the right optic lobe (gray) and the giant cell types of Figure 5 (orange circles, amacrine-like; blue squares, tangential). The mixing length runs from long to short, so that the corners are those of panel A. Types whose mixing index does not reach 0.8 within 1 mm are drawn at 1,000 µm. Named: the four cell types of panel A. Across the optic lobe types, ρ = −0.26; with cable length and synapse count held constant, 0.21. (C) Left: three toy arbors, each with 12 branches of 30 µm on a trunk (gray; large dot, cell body) and one synapse per µm of branch (small dots; inputs violet, outputs amber). Inputs and outputs are assigned at random (intermingled), by branch half (layered) or by branch (polarized). The segregation index (Schneider-Mizell et al., 2016) and the mixing length are given for each arbor. Right: mixing index against path distance for the three arbors (intermingled arbor: mean over 100 assignments). Dots mark the mixing length, the smallest distance at which the index reaches 0.8 (dashed line). (D) Segregation index against mixing length for the 228 types of the right optic lobe. Filled, wide-field types (at most 50 cells per optic lobe); open, other types. Color: the compartmentalization κ of the type (color scale as in Figure 1B). Ringed: CT1. The mixing length is evaluated from 1 µm to 1 mm. Labeled: LPi09 (LPi34 of Nern et al., 2025; FlyWire names throughout). LPi09 and LPi11 (LPi43) relay signals between adjacent layers of the lobula plate (Mauss et al., 2015) and resemble the layered arbor (segregation index 0.00; mixing length 11 and 10 µm).

## Results

### Voltage spreads through an HS-cell but stays local in CT1

HSE is one of the three HS-cells of an optic lobe. Its dendrite lies in the lobula plate, and its axon runs to the central brain. The terminals of CT1 fill two neuropils of the optic lobe, the medulla and the lobula, and a long thin neurite joins them to the cell body (Figure 1A). The HSE-cell has 5.6 mm of cable in total, and the CT1-cell has 104 mm.

We modeled each cell as a passive cable without voltage-gated channels, built as a tree of cylinders from its skeleton (Methods). All cells were given the same membrane resistance (*R*_m_ = 20 kΩ cm²), and other values are tested below. The simplest experiment in such a model is to inject a steady current at one point and to see where the voltage goes, and we did this at one input synapse of each cell (Figure 1B). In the HSE-cell the voltage reaches the whole cell, and all of its membrane depolarizes to more than 1/e (37%) of the voltage at the injection site. In the CT1-cell only 0.3% of the membrane exceeds 1/e (enlarged view in Figure 1B), and the rest of the cell is hardly affected.

A single injection characterizes only one site. To describe all sites together, we define the coupling between two sites as the fraction of the voltage at one site that arrives at the other, averaged over the two directions (geometric mean; Methods). A coupling of 1 indicates that two sites share one voltage, and a value close to 0 indicates that they do not influence each other. Figure 1C shows the coupling between all parts of each cell. The HSE-cell is highly coupled throughout, whereas in the CT1-cell coupling is confined to small blocks, the neighborhoods of single branches. We summarize the coupling map of a cell by a single number, its compartmentalization κ. It is 1 minus the average coupling between a part of the cell and the rest, with each part weighted by its membrane area. For a cell whose parts share one voltage κ is 0, and it approaches 1 when the parts are mostly isolated. The HSE-cell has κ = 0.23 and the CT1-cell 0.96, compared with a median of 0.10 for the small columnar type Mi1.

The coupling also lets us divide a cell into electrically separate compartments (Figure S1; Methods). The HSE-cell forms one compartment and the CT1-cell 135. Because this number depends on a threshold, we use κ for the survey of cell types below. All measures were computed on the whole skeleton of each cell (Methods).

### Inputs and outputs lie apart in the HS-cell and side by side in CT1

The second property is where the output synapses of a cell lie relative to its input synapses (Figure 2A). The HSE-cell has 10,087 input and 972 output synapses. The inputs cover the dendrite and the outputs cluster at the end of the axon, so this cell is polarized. The CT1-cell has 74,505 input and 110,708 output synapses, which lie side by side in every terminal, so its input and output synapses are completely intermingled. The segregation index of Schneider-Mizell et al. (2016) quantifies this arrangement by splitting the arbor at the cut that most input–output paths cross. The index is 0 when both parts contain the same mix of inputs and outputs and 1 when the cut separates them. It is 0.57 for the HSE-cell and 0.00 for the CT1-cell.

To see what this arrangement means for signal propagation, we computed how much of the voltage of each input synapse is lost on the way to the output synapses of the cell (mean over the output synapses; Figure 2B). The mean of this loss over all the input synapses is the input–output loss of the cell, Λ. It ranges from 0, when the outputs see the full voltage of the inputs, to nearly 1, when they see almost none of it. In the HSE-cell the inputs lose 43% on average, although they lie hundreds of micrometers from the outputs. In the CT1-cell they lose 97%, although every input has outputs next to it (enlarged view in Figure 2A). This is because nearly all outputs of the cell lie in distant terminals, which the voltage does not reach. A high Λ thus means that an input reaches only a few of the outputs of its cell, not that it reaches none.

### Local processing needs both properties: the HS-cell has neither, CT1 has both

Our hypothesis is that local processing needs both properties (Figure 3A). A compartmentalized cell whose outputs all lie in one place still sends one signal, and an intermingled cell that shares one voltage works as one unit. Only a cell that is compartmentalized and intermingled can send different signals from different places. The two example cells lie at opposite corners of this scheme. The HSE-cell is compact and polarized. Its dendrite collects the inputs, the voltage spreads to the axon, and the outputs all send one signal. In the CT1-cell, which is compartmentalized and intermingled, each part of the arbor has its own inputs and outputs, and its voltage does not reach distant parts. The other two corners of the scheme are occupied as well. The H1-cell is compartmentalized but polarized (type medians: κ = 0.70, segregation index 0.94), and Dm15 is intermingled but compact (κ = 0.08, segregation index 0.00). By our hypothesis, both pool their input signals.

Of the two electrical measures, κ uses only the shape of the cell, whereas the input–output loss Λ also depends on the positions of its synapses. Across the 228 cell types intrinsic to the right optic lobe (1,017 cells; medians per type), Λ follows κ closely (ρ = 0.98; Figure S2; Methods). We therefore use κ as the electrical measure in the survey below, and the segregation index and the mixing length as the anatomical ones.

### Wide-field cells differ in how closely their inputs and outputs are intermingled

The segregation index measures polarity at the scale of the whole arbor, but it does not say how close inputs are to outputs. For this we use the mixing length, the distance one must go along the arbor before inputs and outputs are mixed in nearly the proportion of the whole cell. For every distance *s* we take all pairs of synapses less than *s* apart and compute the fraction of pairs that consist of one input and one output. The mixing index is this fraction relative to the fraction among all pairs of the cell. An index near 0 means that nearby synapses are all of one kind, and an index of 1 that they are mixed as in the whole cell. The mixing length is the smallest distance at which the index reaches 0.8 (Methods). Its type medians are 3.6 µm for CT1, where an input has outputs within a few micrometers, and 316 µm for HSE, where it has them only at the other end of the cell. We call a cell polarized when its segregation index is high and intermingled when its mixing length is short.

A toy example shows that a cell can be neither polarized nor intermingled (Figure 3C). In a layered arbor, with inputs on the proximal half and outputs on the distal half of every branch, no single cut separates inputs from outputs. Its segregation index is 0.00, like that of an arbor with randomly placed synapses (0.00). The mixing length distinguishes the two (1.1 µm for the random and 20 µm for the layered arbor). It is longer still (112 µm) in a polarized arbor, with inputs on one half of the branches and outputs on the other. Because the mixing length is a distance, it can be compared with the distance over which voltage spreads.

The mixing length separates wide-field types that the segregation index does not (Figure 3D). Among the 120 types with at most 50 cells per optic lobe, three quarters have a segregation index of at most 0.048, whereas the mixing length spans 1.4 to 160 µm (10th to 90th percentile). The mixing length replicates between the two optic lobes (Figure S3B) and agrees with other anatomical measures (Supplementary Note 1).

With an electrical and an anatomical measure for every cell type, the types can be placed in the plane of the two measures (Figure 3B), whose corners are those of Figure 3A. The two measures are nearly independent. Types with a short mixing length tend to be more compartmentalized (ρ = −0.26; 95% CI −0.38 to −0.14), but this comes from size, because cells with more cable are both more compartmentalized and more intermingled. With cable length and synapse count held constant, the relation is weak and of the opposite sign (0.21; 0.08 to 0.31; Figure S4), so neither measure can stand for the other. All four corners of the plane are occupied, with the amacrine-like giants in the corner of local processing and the HS- and VS-cells in the opposite corner.

### Cable length predicts compartmentalization for many cell types

The compartmentalization of a cell depends on how much cable it has. A simple rule approximates this dependence, κ ≈ *L*/(*L* + *L*_0_), where *L* is the cable length of the cell and *L*_0_ is the cable length at which a cell is half compartmentalized. We call it the size rule. It follows from the cable equations if the neurites of all cells are alike in thickness and in local geometry (Methods, Equations 5 to 7), and they nearly are. Across types, κ and *L* correlate with ρ = 0.95 (95% CI 0.92 to 0.96), and the single value *L*_0_ = 2.7 mm fits all types with *R*^2^ = 0.92 (Figure 4A). Of the three measures of size that the reconstruction gives, cable length predicts κ best. The same rule fits less well when the surface area or the volume of the cell takes the place of cable length (*R*^2^ = 0.87 and 0.79). Adding both to cable length hardly improves the prediction (*R*^2^ = 0.94 compared with 0.93 in a regression on the logarithms; Supplementary Note 1). The order of the types by κ is reproduced in the left optic lobe and in a male optic lobe (Nern et al., 2025; Figure 4B).

**Figure 4.**
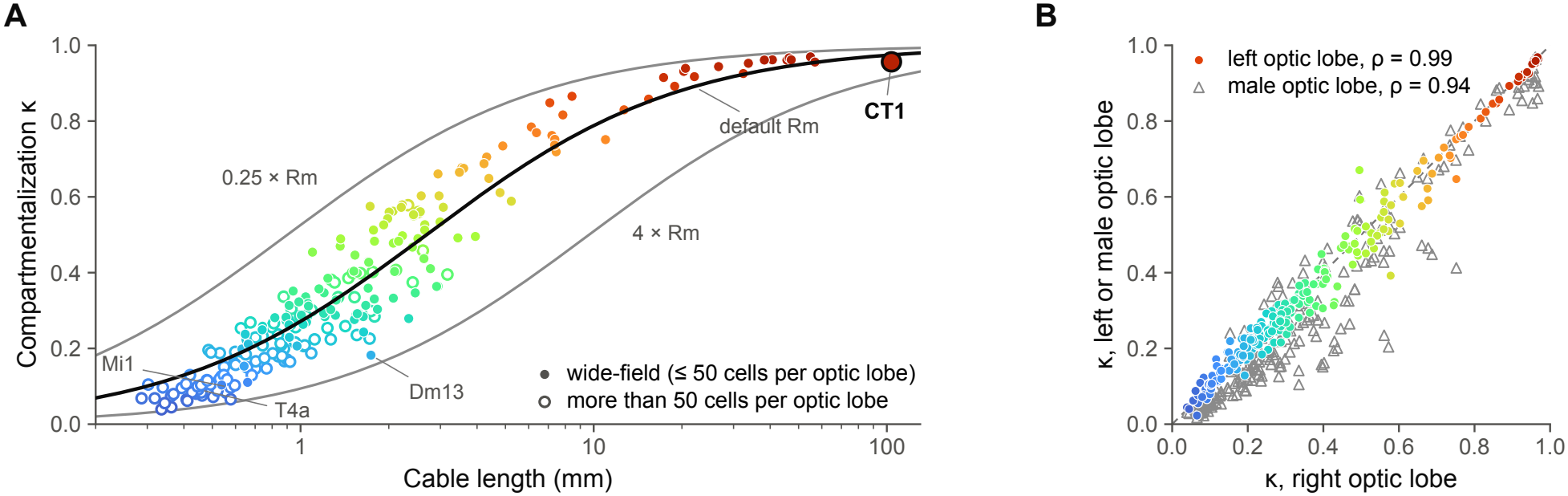
The size rule. (A) Compartmentalization κ against cable length for the 228 types of the right optic lobe. Curves: *L*/(*L* + *L*_0_) with *L*_0_ = 2.7 mm at the default membrane resistance *R*_m_, and 0.90 and 9.6 mm at 0.25 and 4 times the default. Filled, wide-field types (at most 50 cells per optic lobe); open, other types. Color also shows κ (color scale of Figure 3D), so that a type has the same color in every figure. Ringed: CT1. (B) κ of the same types in the left optic lobe (dots in the color of the type; 226 types) and in a male optic lobe (open gray triangles; 221 types matched by name) against the right optic lobe. Dashed line: equal values.

Intermingling increases with cable length too (segregation index, ρ = −0.62; mixing length, ρ = −0.37), so on average the optic lobe cell types with the most cable are both compartmentalized and intermingled. The size rule provides a baseline, and a cell type is of interest when it is more or less compartmentalized than its cable length predicts.

### Giant neurons come in two designs

The largest neurons of the visual system show the two properties at their extremes. We measured all 69 cells of 31 cell types with one or two cells per optic lobe, which we call giants (Table S1). Of these types, 15 are amacrine-like (CT1, Am1 and the largest LPi, Li, Sm and Pm types) and are also among the optic lobe types above. The other 16 are lobula plate tangential types (HS, VS, CH, H1, H2 and HST; Scott et al., 2002; Joesch et al., 2008; Schnell et al., 2010; Boergens et al., 2018). Nearly the same amacrine-like group is selected by a simple rule, at most two cells per optic lobe and at least 15 mm of cable. The optic lobe types that meet it are these 15 types and four more, Li27 (Li12), Li28 (Li16), Li29 (Li31) and Pm12 (Pm11), which are built like them (κ = 0.86 to 0.93).

The amacrine-like giants have long, thin neurites (median 42 mm of cable and median equivalent diameter 0.57 µm, computed from the surface area of the cell). Their synapses are intermingled (mixing length 6.0 µm), and they are compartmentalized (κ = 0.96). CT1 has the most cable, 102 mm. The HS- and VS-cells are built the opposite way. HSE has 5.4 mm of cable and is twice as thick (1.16 µm), its inputs lie apart from its outputs (segregation index 0.55), and it is compact (κ = 0.22). All eleven HS and VS types (HSN, HSE, HSS and VS1 to VS8; HST is counted on its own) are of this kind (equivalent diameter 0.96 to 1.41 µm; κ = 0.14 to 0.28).

Cable length explains only part of the difference. We compared each tangential type with the optic lobe types of similar cable length (within a factor of 1.5). Of the 16 tangential types, 14 are the least compartmentalized of their comparison group, and the other two (HST and VS7) are at its 6th and 4th percentile (Figure 5A). The giants also differ in diameter, and across the 31 types the thicker a cell is, the further its κ lies below the size rule (ρ = −0.91; 95% CI −0.95 to −0.80; Figure 5B). The relation also holds within each group (ρ = −0.70 among the amacrine-like and −0.68 among the tangential types) and when related types are merged into 12 families (ρ = −0.96; 95% CI −1.00 to −0.75). Area and volume accordingly improve the prediction of κ from cable length among the giants (*R*^2^ = 0.99 compared with 0.94; Supplementary Note 1), whereas across the optic lobe types they add little. As in any cable model, thicker cells are more compact. What the data add is that the two groups differ in diameter, which we took from the surface area of the cell and not from the radii that the model uses.

**Figure 5.**
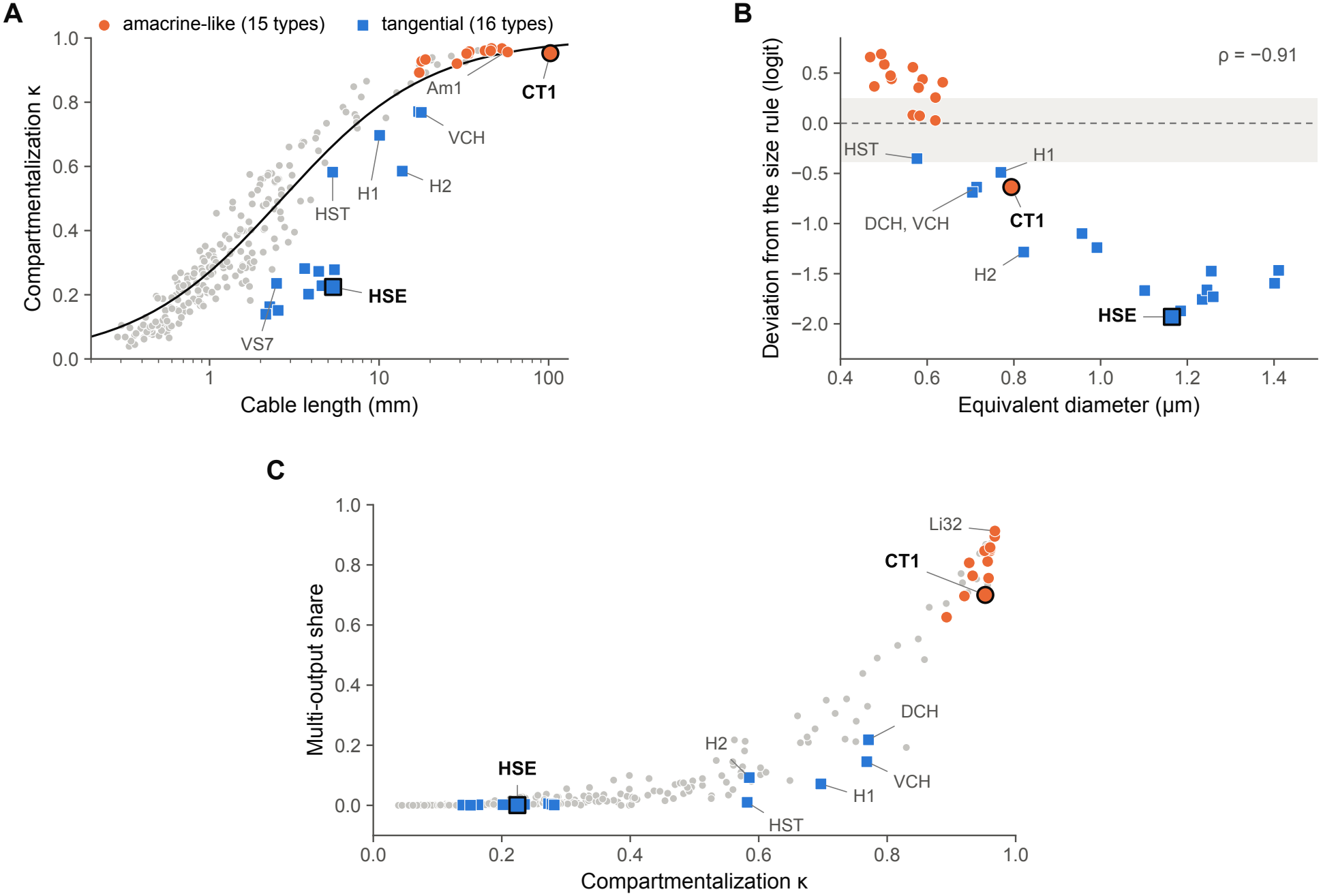
Giant neurons of two designs. (A) Compartmentalization κ against cable length for the giant cell types (Table S1; medians over all cells of both optic lobes), drawn over the optic lobe types (gray dots) and their size rule (curve; Figure 4A). In all panels, orange circles are amacrine-like types and blue squares are tangential types, and the types of the two example cells of Figures 1 and 2 are ringed and named in bold. (B) Deviation from the size rule, logit κ − ln(*L*/*L*_0_), against the equivalent diameter (surface area per unit cable length, divided by π). Dashed line: the size rule. Band: interquartile range of the optic lobe types. Neurite radius is an input of the model. (C) Multi-output share against κ for the giant cell types, drawn over the optic lobe types. HST, FlyWire annotation LPT04_HST. All panels at the default membrane resistance.

Whether a cell can send more than one signal depends on both properties, which the multi-output share combines. If every output synapse of a cell saw the same weighted sum of its inputs, the cell would send one signal, however many output synapses it has (Seung, 2025). The multi-output share is the fraction of the coupling between input and output synapses that a single such signal cannot account for (Methods). It vanishes for an isopotential cell and for a cell in which one cut separates all inputs from all outputs, and it describes the passive cell at steady state. In a second sample of 810 cells drawn from the whole brain (Methods), it increases with κ (ρ = 0.81) and for a given κ it decreases with the segregation index (partial ρ = −0.45; 95% CI −0.50 to −0.39; Figure S5).

The giant cells lie at the two ends of this measure (Figure 5C). The 15 amacrine-like types have shares of 0.63 to 0.91, and for the median type one output signal accounts for 16% of the coupling between inputs and outputs. Li32 has the highest share (0.91), with inputs and outputs intermingled within 1.6 µm. CT1, the one type of the group with published physiology, has a share of 0.70. In the HS and VS types the shares are at most 0.01. We call a cell one unit when its share is below 0.05, so at the default membrane resistance each of these types is one unit in the model. This statement concerns the voltage that reaches the output synapses, and local calcium signals within the dendrites of tangential cells are not excluded (Single and Borst, 1998; Haag and Borst, 2002). Of the five types that lie between the two designs, H1, H2 and HST are polarized (segregation index 0.57 to 0.94). Their κ lies between those of the two designs (0.58 to 0.70), and their shares do not exceed 0.09. DCH and VCH are as intermingled as the amacrine-like cells (mixing length 2.4 and 2.1 µm) but less compartmentalized (κ = 0.77), with shares of 0.22 and 0.15.

The model also gives a distance that imaging could test. We define the electrical footprint of a synapse as the connected part of the arbor in which a steady voltage change at the synapse keeps at least 1/e of its amplitude. We describe the footprint by the path distance within which 90% of it lies and by the fraction of the output synapses of the cell that it contains (medians over 30 input synapses of a cell; Methods). In the amacrine-like giants the footprint reaches 30 to 88 µm and contains 0.2% to 8% of the output synapses (30 µm in CT1, 67 µm in Am1 and 83 µm in Li32; Table S2). Two sites of such a cell that lie further apart along the arbor should carry different signals. In the HS- and VS-cells the footprint is the whole cell at the default membrane resistance. Seung (2025) predicted receptive fields of Dm cells in a related way, by thresholding the transfer resistances.

### The two designs hold across membrane resistance, neurite radius and synaptic load

All of these values depend on the specific membrane resistance *R*_m_, which the model takes as equal in all cells. Published estimates lie on both sides of our default. At our axial resistance, the model that reproduces the isolation of CT1 terminals (Meier and Borst, 2019) corresponds to *R*_m_ = 4 kΩ cm^2^. The attenuation of voltage responses along Mi1 (Yang et al., 2016) corresponds to 1.8 kΩ cm^2^, and passive models fitted to the HS- and VS-cells of the blowfly (Borst and Haag, 1996; Dan et al., 2018) correspond to 10 kΩ cm^2^. Fits to recordings of antennal lobe projection neurons, the source of our default, correspond to 10 to 40 kΩ cm^2^ (Gouwens and Wilson, 2009), and the parameters calibrated on the input resistance of T4 correspond to 37 kΩ cm^2^ (Groschner et al., 2022; Supplementary Note 2).

We repeated the electrical measures for *R*_m_ values from 1 up to 80 kΩ cm^2^ (Supplementary Note 2; Table S2). A lower resistance makes every cell more compartmentalized, but the order of the optic lobe types by κ is preserved (ρ = 0.997 at 4 and 0.995 at 2 kΩ cm^2^), and the two designs remain distinct at every value. At an *R*_m_ value of 2 kΩ cm^2^, the amacrine-like giants have multi-output shares of 0.88 to 0.98, and the HS- and VS-cells have shares of 0.054 to 0.182. Whether an HS- or VS-cell is strictly one unit depends on the value of *R*_m_. All of them are one unit at 10 kΩ cm^2^, the value fitted to these cells (shares of at most 0.019), some of them at 4 kΩ cm^2^ (shares of 0.014 to 0.075), and none at 2 kΩ cm^2^. Of the five types between the designs, DCH, VCH, H1 and H2 approach the amacrine-like cells at low resistance (shares of 0.54 to 0.84 at 2 kΩ cm^2^), whereas HST stays with the HS- and VS-cells (0.13).

The designs also remain distinct under other changes (Table S2; Supplementary Note 2). When we halve or double every neurite radius below 0.25 µm, κ is at most 0.31 in the HS and VS types and at least 0.86 in the amacrine-like types, and the size rule keeps its form. A conductance of 10 pS at every input synapse amounts to 86% to 93% of the membrane conductance of the HS and VS types. With this load their shares are 0.047 to 0.224, and those of the amacrine-like giants are 0.91 to 0.98.

## Discussion

We described each neuron by two measures: its electrical compartmentalization, a value between 0 and 1, and its mixing length, the distance over which its input and output synapses are intermingled. We applied these measures to 228 cell types intrinsic to the optic lobe of the fruit fly *Drosophila* and to 16 types of lobula plate tangential cells, which extend beyond it. Experimental data exist for some of these cell types but not for most.

### Comparison with published recordings

Voltage imaging (Hao et al., 2026) showed that the signal differs between parts of the arbors of CT1, Dm9 and LMa1 (MeLo13). Calcium imaging showed that two cell types that span many columns, Pm09 (Pm3) and TmY16, have receptive fields as small as that of a columnar cell (Currier and Clandinin, 2025).

For 34 optic lobe cell types, published physiology indicates whether signals differ between parts of the arbor (local) or are alike across it (pooling), or leaves this unclear (ambiguous). The evidence is based on voltage recordings in 16 cell types and calcium imaging in 18 cell types (Table S3; Figure S6A). Some sources do not distinguish subtypes, and counting these as one unit gives 9 local and 13 pooling units. We express how well a score separates the two groups by the area under the ROC curve (AUC), the probability that a local unit scores above a pooling unit (0.5 is chance and 1 is perfect separation). κ separates them (AUC = 0.84; 95% CI 0.62 to 1.00), as does the multi-output share (0.91; 0.76 to 1.00), and the mixing length is shorter in the local units (median 5.6 compared with 13 µm). With size held constant, κ no longer separates the groups (0.44; 0.20 to 0.70; Figure S6B). This is expected, because a type can be called local only if its arbor is larger than its receptive field, so the labels themselves are tied to size. Among the units that rest on voltage recordings, κ and cable length give similar AUC values, and too few units remain to tell the two scores apart (Table S4; Supplementary Note 3).

Deviations of κ from the size rule point in the same direction as the recordings. Among the 94 visual projection neurons of the whole-brain sample, the three types with pooled signals (LC4, LC11 and LPLC2) are less compartmentalized than their cable length predicts. Their type medians lie at the 5th, 10th and 18th percentile of the deviation from the size rule among these cells. LC14b, whose signals are local, is more compartmentalized than predicted (96th percentile), although its multi-output share is below the cut-off of 0.05 (0.01; Supplementary Note 3).

The model disagrees with the recordings for two types, Y3 and Dm13, which show local signals in recordings but are compact in the model. The arbors of Y3 differ in voltage as much as those of LMa1 (Hao et al., 2026). The model agrees for LMa1, which is compartmentalized (κ = 0.66), but not for Y3 (κ = 0.16). The calcium receptive field of Dm13 is smaller than its arbor (Currier and Clandinin, 2025), yet of the 228 types Dm13 has the lowest κ relative to its cable length and synapse count (0.18, where the size rule gives 0.39). Like the HS- and VS-cells, it is thick (Supplementary Note 3).

### Predictions

Giant neurons of the fly visual system follow two designs. Amacrine-like cells, of which CT1 is the best-known example, spread tens of millimeters of thin neurite, with input and output synapses only micrometers apart. In a passive model, only the output synapses close to an activated input synapse receive its signal, and all others remain unaffected. HS- and VS-cells have less cable and thicker neurites, their inputs lie apart from their outputs, and their parts are coupled far more strongly. The contrast holds for *R*_m_ values from 1 to 80 kΩ cm^2^, when the radius of thin neurites is halved or doubled, and under synaptic load. For the 14 amacrine-like giants without published physiology, the model therefore predicts that distant parts of the arbor carry different signals, as they do in CT1 (type medians of the multi-output share, 0.63 to 0.91; Table S1). Examples are Li32, Sm42 (Cm34), Am1 and LPi15 (LPi21).

Across the optic lobe, compartmentalization follows cable length. The same holds in the whole-brain sample (ρ = 0.93) and among its 166 cells of the central brain alone (ρ = 0.94; Table S6), so the relation is not special to the optic lobe. The arrangement of the synapses cannot replace cable length as a predictor of compartmentalization. With size held constant, κ is hardly related to the segregation index (−0.13) or to the mixing length (−0.06) in the whole-brain sample (Figure S4). Cable length is therefore the baseline, and the cell types of interest are those that depart from it. The tangential cells lie below it, in line with their larger diameter. LC14b lies above it and LC4, LC11 and LPLC2 lie below it, as their voltage signals suggest, whereas Dm13 is more compact in the model than its signal suggests.

Y3 shows local signals but is compact in the model (κ = 0.16). Between its arbors the model gives a somewhat more uniform voltage than the recordings of Hao et al. (2026) show (Supplementary Note 3). A leakier membrane does not close the gap, since κ of Y3 is 0.27 at 10 kΩ cm^2^, the membrane resistance of that study. The voltage-gated channels that the model omits could close it (Vieira et al., 2026). For LMa1 the model isolates the arbors in the medulla and the lobula from each other far more than was measured (Supplementary Note 3), but the measured value and that of the model are not the same quantity. The recordings compare the responses of two arbors to a stimulus that drives both, and such responses can be alike without coupling. The model therefore predicts that a stimulus that drives the inputs of one arbor of LMa1 alone should leave the other nearly unchanged. In Dm13 the evidence is a calcium receptive field, and the local signal need not be electrical, since calcium signals differ between arbors of Mi1 and Tm3 that share one voltage waveform (Yang et al., 2016).

### Between pooling and local processing

The two modes of the hypothesis are the ends of a range, and many cell types lie between them. κ and the multi-output share are graded, and the number of electrical compartments of a cell depends on the threshold and on the membrane resistance (Methods). Pooling can also take place at several spatial scales in one cell. Seung (2025) described Dm cells by virtual neurons that pool over nested domains, so that an output synapse weights nearby inputs more strongly than distant ones. The multi-output share measures how far a cell departs from a single pooled signal, and the electrical footprint (Methods) gives a length scale for these domains. Pooling at several scales is also possible in polarized cells. Polarization concerns where the outputs lie relative to the inputs and leaves open how the inputs are weighted. The branches of a dendrite can pool their own inputs before the cell combines them, as the local calcium signals in the dendrites of tangential cells suggest (Single and Borst, 1998; Haag and Borst, 2002). In a passive cell with its outputs in one place, such pooling changes the weights of the sum that the cell sends, while the cell still sends one signal. With voltage-gated channels, which the model omits, a branch could compute on its own.

Our measures count every input synapse separately. The synapses that a cell receives from one partner carry one signal, so one could count partners instead of synapses, and a cell would then have fewer independent inputs. This presupposes that the partner itself sends one signal, which is the question asked here.

### Limitations

First, the membrane resistance is not calibrated. Published estimates of *R*_m_ range from about 2 to 40 kΩ cm² at our axial resistance, and the HS- and VS-cells are all one unit only above a value between 5 and 10 kΩ cm².

Second, the model is passive and describes one cell at a time, whereas H1 and H2 fire action potentials and HS- and CH-cells are electrically coupled to each other (Haag and Borst, 2002). That the model describes the steady state matters less. The length constant of a cable shrinks only slowly with the frequency of the signal (Methods), and at the membrane time constant of the model (20 ms) it keeps 88% of its steady-state value at 10 Hz and falls to half at 55 Hz. At 10 kΩ cm² (10 ms) it falls to half at 110 Hz. Fast signals spread less than steady ones (Zador et al., 1995), so a cell that is compartmentalized at steady state remains so at every frequency, whereas a compact cell is compact only for signals slower than these frequencies. Across the optic lobe types, κ rises by a median of 0.04 at 10 Hz and of 0.24 at 50 Hz, and the order of the types is preserved (Supplementary Note 2).

Third, the geometry is approximate. A skeleton made from a mesh follows the length and the branching of the neurites that the mesh resolves, but it can be wrong where a cell touches itself. There a branch can be cut in two and linked only through the thin contact, and we reconnected such branches in all cells (Methods). The repair moved at least one connection in 30% of the cells, mostly large ones, but κ changed by more than 0.01 in only 4% of the cells and by more than 0.05 in 5 cells. κ and the results built on it therefore do not rest on the repair, whereas the number of compartments of the largest cells does. CT1 has 107 compartments without the repair and 135 with it, although the number of nodes of a model of the optic lobe (see below) changes only from 39,524 to 39,562. Branches can also be missing or false. The radii of thin neurites appear to have a floor, since the median radius of the skeleton nodes of a cell hardly differs between types (interquartile range, 0.143 to 0.160 µm). The main results hold when these radii are halved or doubled, and they hold on a second set of skeletons (Methods). Even a correct skeleton replaces the shape of the cell by a tree of cylinders, which may misstate the axial resistance in swellings and terminals, where a neurite is not a cylinder. At the first of the two parameter sets of Seung (2025), Dm6 is more compact in our model than in his voxel model (Table S5), and we have not traced the cause.

### Relation to earlier work

Hao et al. (2026) surveyed the passive compartmentalization of 717 optic lobe cell types, showed that it follows morphology, and posed the question of pooling versus local processing. Their index and ours answer different questions. Theirs follows the voltage from the site of the strongest input to the output synapse that it reaches least, at half our membrane resistance, and so indicates whether a cell can hold different voltages at all. κ averages the coupling over the whole membrane, and Λ averages it over all pairs of an input and an output synapse, so both indicate how much of the cell holds different voltages. Their index and ours can therefore disagree on a cell, as they do for Y3 and LMa1 (Supplementary Note 3). Seung (2025) computed the resistance matrix between the input and output synapses of three Dm cells. On the same three cells our model gives the same picture, with a point neuron for Dm15, several output signals for Dm17 and a dependence on the parameters for Dm6. At the first of his two parameter sets, our error for Dm6 is smaller than his (Table S5). Ziyin et al. (2026) counted the slow relaxation modes of passive cells, which rank CT1 and VCH as our compartments do (Supplementary Note 4). Passive models on connectome skeletons have also been fitted to recordings (Moreno-Sanchez et al., 2024).

To this work we add (i) cable length as a baseline with which a cell type can be compared; (ii) the arrangement of the synapses, measured in the same cells as the electrical coupling; (iii) the two designs of giant neurons, with a prediction for 14 cell types; (iv) the electrical footprint, a distance that can be compared with a receptive field or with voltage imaged at two sites; and (v) the number of nodes that each cell type needs in a network model. On a skeleton these measures need no resistance matrix and take seconds for the largest cell (Methods), so the passive model of a single neuron can be computed on demand. The Neuron Biophysics page of Codex does so for the neurons of the connectomes it serves, which include two reconstructions of a whole central nervous system. Outside the brain analyzed here it uses coarser skeletons and does not find the compartments.

### Experimental tests

Two tests of the predictions are possible. The first is voltage imaging at two sites of one arbor during local visual stimulation. Suppose that one of the amacrine-like giants expresses a voltage indicator and that a small stimulus is confined to the columns of one site. In these cells the footprint reaches 30 to 88 µm at the default *R*_m_ value of 20 kΩ cm² and 26 to 53 µm at 4 kΩ cm². If a second site lies further away along the arbor than the footprint, its voltage should change by less than 1/e of the change at the first site, and if it lies closer, by more. In an HS- or VS-cell, the same measurement distinguishes the default from 4 kΩ cm². At the default the footprint is the whole cell, whereas at 4 kΩ cm² it reaches a median of 64 µm across these types and contains 13% of the cable.

The second test can use published data on the cell types whose receptive fields have been measured at single terminals or branches. In these types the receptive field should extend no further than the columns that the footprint covers, together with the receptive fields of the inputs within it. This comparison would test the model beyond cell size.

### Consequences for connectome-based network models

Network models usually treat every neuron as one isopotential unit. Our results show for which cells this holds. For the others they suggest a recipe, which is to give a neuron as many nodes as it has electrical compartments and to give each node the synapses of its compartment. A compartment is a part of the cell within which on average at least 1/e of the voltage at an input synapse arrives at an output synapse (Figure S1; Methods). This criterion is lenient, since a compartment may lose up to 63% of the voltage between its inputs and its outputs on average, and the count at this threshold is therefore low. The CT1-cell has 135 compartments at 1/e and 337 at a threshold of 0.5 (Methods).

Even at this threshold the point-neuron approximation fails for some cell types. At the default membrane resistance, 41 of the 228 cell types of the optic lobe (18%) have more than one compartment in the median cell (Table S7). All of them are wide-field types (41 of the 120), and they account for 0.6% of the 38,421 intrinsic neurons of the 228 types and 10% of the synapses. At 10 and at 4 kΩ cm², 29% and 52% of the types have more than one compartment, with 15% and 28% of the synapses. The lower value corresponds to the model that reproduces the isolation of the terminals of CT1 (Supplementary Note 2). The cost of the recipe is small. A model of the intrinsic neurons of the optic lobe grows from 38,421 nodes to 39,562 at the default and to 41,426 and 48,103 at the two lower values. The increase is only 3% to 25% because most of the added nodes belong to few cells.

At all three values, 110 types with 90% of the neurons have one compartment. The 187 types with one compartment at the default nevertheless lose a median of 26% of the voltage between inputs and outputs, and 25 of them lose more than half. Among them are six cell types with published local signals, three of which (Dm9, LPi11 and TmY16) have more than one compartment at 4 kΩ cm². The other three (Dm13, LPi09 and Y3) have one at every value, and for them the count gives no reason to divide the cell. A polarized cell can have several compartments and still send one signal (Results; Methods), so the count says where a model needs more than one voltage but leaves open how many signals a cell sends.

For CT1 the recipe gives 135 nodes, whereas the recordings (Meier and Borst, 2019) and the network model of Lappalainen et al. (2024) have one unit per column and neuropil. The count at 1/e is therefore not the finest division that a cell supports. That model has 45,669 neurons of 64 cell types on 721 columns and gives one compartment to every other type. Of the 41 types that need more than one node at the default, it contains only CT1, which it divides. Among its 52 types that have a counterpart in our sample, Lai, Lawf1 and Lawf2 need a second node at 10 kΩ cm², and TmY15, TmY4, TmY9q (TmY9b) and TmY9q⊥ (TmY9a) at 4 kΩ cm². The recipe gives the number of nodes, and their coupling would come from the transfer resistances between the compartments. It also inherits the limits of the model, which is passive, describes the steady state and leaves out the electrical coupling between cells.

A preliminary successor of that model is flyvis release v0 (Stefanidi et al., in preparation). According to its model card it has 56,463 neurons of 588 cell types of the right optic lobe of a male fly, and it no longer gives one node to every neuron. A type is divided into one node per column and neuropil if, in a passive cable model of its skeleton, less than half of the voltage passes from the input synapses of one column to the output synapses of the next. The release uses *R*_m_ = 8 kΩ cm² and *R*_i_ = 400 Ω cm, which corresponds to 4 kΩ cm² at our axial resistance. This test divides 20 types, whose 641 neurons become 35,326 nodes. All 20 have a counterpart in our sample and more than one compartment at 4 kΩ cm² (11 of them at the default), so the two approaches agree on these types. Our recipe divides others as well. Of the 118 types with several compartments at 4 kΩ cm², 98 are not among the types that the release divides, and the same is true of 30 of the 41 at the default (Table S7). Part of the difference lies in the criteria. The release asks whether neighboring columns are isolated from each other, whereas our recipe counts the compartments of a cell wherever they lie. A type can therefore have several compartments and still pass the voltage between its columns. In the release a type has either one node or one per column and neuropil, and the nodes of a cell are not coupled to each other. Our recipe gives counts between these two, and its nodes can be coupled through the transfer resistances.

## Methods

### Data

We used version 783 of the FlyWire reconstruction (Dorkenwald et al., 2024; Schlegel et al., 2024) of the brain of a female adult *Drosophila melanogaster* (Zheng et al., 2018), as served by FlyWire Codex (Matsliah et al., 2023). From it we took the skeletons with their node radii, the cell types (Matsliah et al., 2024; Schlegel et al., 2024), the surface area and the volume of each cell, and the positions of the synapses (Yu et al., 2025). We included the synapses between cell pairs connected by at least 5 synapses, counted an output synapse once per postsynaptic partner, and assigned each synapse to its nearest skeleton node. Cell types carry their FlyWire names. Where the name of Nern et al. (2025) differs, it is given in parentheses at first mention, as taken from the name mapping of Codex.

### Cells

The main sample consisted of the cell types intrinsic to the right optic lobe, photoreceptors excluded. For each type we measured up to 5 cells, drawn at random (fixed seed) from the cells with at least 50 input and 50 output synapses, and types without such a cell were left out. This gave 1,017 cells of 228 types (18 types with one measured cell, 13 with two), and the same sampling gave 1,007 cells of 226 types in the left optic lobe. Values of a type are medians over its measured cells. Wide-field types are those with at most 50 cells in the optic lobe (120 types). We took the number of Mi1 cells of the optic lobe (796) as its number of columns. For the male optic lobe (version 1.1; Nern et al., 2025) we computed only κ, in up to 3 cells of each of the 221 types that the name mapping matches to a type of the main sample.

The whole-brain sample had 810 cells with at least 50 input and output synapses. Of these, 200 were drawn at random, and one cell of each of 10 types was added by hand (CT1, Am1, LMa3, DCH, VCH, H2, VS1, HSE, Mi1 and T4a). The other 600 were stratified by cable length in 6 logarithmic bins of 100 cells, drawn in turn from the super-classes of the FlyWire annotation, with at most 3 cells per type. The statistics of this sample are across cells, and it includes spiking cells and cells truncated at the edge of the brain volume.

The giant cell types (Table S1) were chosen by hand, and we measured every cell of these types in both optic lobes. The projection neuron types LC4, LC11, LPLC2 and LC14b were measured in up to 5 cells of the right side. Figures 1 and 2 show the HSE-cell that FlyWire annotates as right and the CT1-cell of the right optic lobe (root IDs 720575940629148007 and 720575940626979621, linked to the Neuron Biophysics page of Codex). The cell body of this CT1-cell is annotated left. The values quoted with these figures are those of the two cells shown, whereas elsewhere the values of a giant cell type are medians over its cells.

### Passive model

Each skeleton node was a cylinder with the radius of the node, connected to its parent node by the axial resistance of its own cross-section. A missing radius was set to that of the parent node. The specific membrane resistance *R*_m_ was 20 kΩ cm², the value that Seung (2025) adopted from Gouwens and Wilson (2009), and the axial resistivity *R*_i_ was 200 Ω cm, both uniform over the cell and equal in all cells. Skeletonization leaves short runs of nodes that are too thin. We corrected a run of up to 5 nodes (with or without branch points) if it was thinner than 0.25 times the radius of the nodes on both of its sides and these nodes had radii above 1 µm. Such a run was given the radius of the thinner side.

Skeletons made from a mesh can also be broken where a cell touches itself. There a branch can be cut in two, and the tree then links the two halves only by a detour through the thin contact. We reconnected such branches with the repair of the Neuron Biophysics page of Codex. The repair joins two nodes where their positions, the mesh or the spread of a current injected at the cell body indicate that they belong to one branch. It then cuts the detour that linked them before, at the point where a twig leaves it. Radii and node positions are unchanged, and the criteria are described in the methods of that page. To see what the repair changes, κ was also computed for every cell on its skeleton without the repair.

No skeleton was reduced, so every skeleton node is a node of the model (421,996 in the CT1-cell of Figure 1). The conductance matrix *G* of the tree is symmetric. Its diagonal entry for a node is the leak conductance *g_j_* of the node plus the sum of the axial conductances to all nodes it is connected to. Its off-diagonal entries are the negative axial conductances between connected nodes, and zero for nodes that are not connected. The steady-state voltages for injected currents *I* are

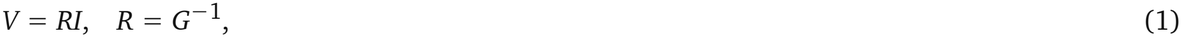

where *R_jk_* is the transfer resistance between nodes *j* and *k*. Synaptic conductances, active conductances and gap junctions were not modeled. κ and the multi-output share were also computed with 0.25 and 4 times *R*_m_.

### Electrical measures

The coupling between two nodes is their transfer resistance normalized by the square root of the product of their two input resistances, *R_jj_* and *R_kk_* (Equation 2). It equals the geometric mean of the two voltage ratios between the nodes (the reciprocals of the voltage attenuations of Zador et al., 1995). Compartmentalization κ is one minus the mean coupling of a node to all other nodes, averaged over nodes. In both the mean and the average, a node is weighted by its fraction of the membrane area, *w_j_* = *g_j_*/Σ*_i_g_i_*:

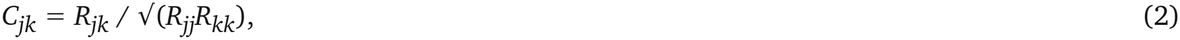

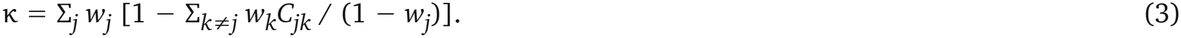

With *a_j_* and *b_k_* the fractions of the input and of the output synapses on nodes *j* and *k*, the input–output loss is

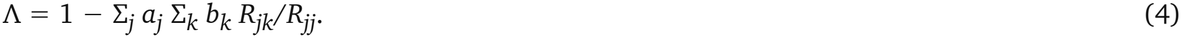

The shuffled value of Λ is its mean over all assignments of the labels input and output to the same synapses. This mean equals one minus the mean of *R_jk_*/*R_jj_* over all ordered pairs of distinct synapses and was computed exactly. The excess loss is Λ minus the shuffled value. Across the types of the right optic lobe the shuffled value correlates with κ at ρ = 0.99, and the real positions raise Λ above it by a median of 0.011 (4% of Λ). For synapses distributed like the membrane, *a* = *b* = *w*. A current proportional to *g* produces a uniform voltage, so Σ*_k_g_k_R_jk_* = 1. Let *R*_∞_ = 1/Σ*_i_g_i_* = *R*_m_/*A* be the input resistance of the cell if it were isopotential. The loss for this uniform distribution, Λ_u_, then becomes

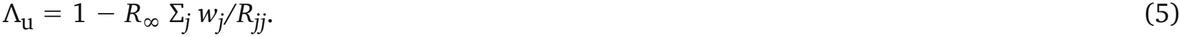

Leaving out the term *k* = *j* in Equation 3 can only raise κ, because *C_jk_* ≤ 1 = *C_jj_*. The geometric mean of the two voltage ratios of a pair is at most their arithmetic mean. Therefore

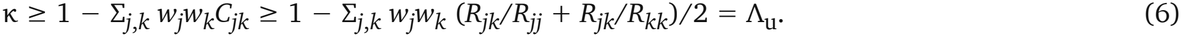

Across the types of the right optic lobe κ and Λ_u_ correlate at ρ > 0.999, and κ exceeds Λ_u_ in all 1,017 cells, by at most 0.019. With *R_jj_* = *R*_∞_ + *r_j_*, a local part *r_j_* ≈ *r* at all sites, and *A* = *cL*, Equation 5 gives the size rule

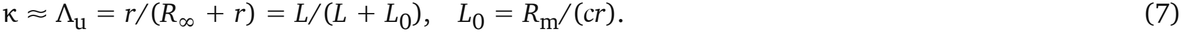

*L*_0_ was fitted as the median over types of *L*(1 − κ)/κ, and *R*^2^ is one minus the mean squared error of the rule over the variance of κ. The deviation of a type from the rule is logit κ − ln(*L*/*L*_0_). For the multi-output share, the couplings between the nodes with output synapses (rows *k*) and those with input synapses (columns *j*) were weighted by synapse counts *n*: *B_kj_* = √*n_k_*^out^ *C_kj_* √*n_j_*^in^. With σ*_i_* the singular values of *B* in decreasing order,

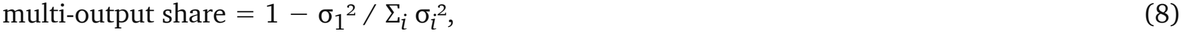

which is 0 when *B* has rank one. The criterion of Seung (2025), which we call the rank-one error, is Equation 8 applied to the transfer resistances *R_jk_* themselves and not to the couplings. We computed both for his three cells at his two parameter sets, which at our *R*_i_ are 0.8 and 0.2 times our *R*_m_ (*R*_m_/(4*R*_i_) = 20 and 5 cm; Table S5). The two measures nearly agree in every case and differ most for Dm17 at 5 cm (0.64 and 0.56). Our model gives the same picture as his voxel model. Dm15 is a point neuron at both sets (error of at most 0.002), Dm17 is one at neither (0.18 and 0.64), and Dm6 is nearly one at 20 cm (0.06) but not at 5 cm (0.35). For Dm6 at 20 cm his error is about 0.2. Because our rank-one error is his criterion computed in our model, this difference (0.06 compared with about 0.2) lies in the models or in the synapses used. Our model consists of cylinders on a skeleton, and his of the voxels of the segmentation. As an analog of the Electrical Uniformity Index of Hao et al. (2026) we used 2*A*/(1 + *A*) with the mean voltage ratio *A* = 1 − Λ. Their index takes the output synapse with the largest loss from an input site, so the two are not the same.

### Nodes of a network model

To estimate the number of nodes of a network model (Discussion), we counted the electrical compartments in every cell of the main sample (up to 5 cells of each cell type of the right optic lobe). The counts were made at the threshold 1/e (next section) and at 20, 10 and 4 kΩ cm^2^. At the default we also counted them on the skeletons without the repair. A cell type was given the median count of its cells. The number of nodes of a model is the sum of these counts over all cells of the types. These cells are the neurons intrinsic to the optic lobe, without the photoreceptors and without the neurons that project to or from the central brain. With the mean count of a type in place of the median, the number of nodes changes by at most 1.3% at the three membrane resistances. If each type is given the count of its cell with the fewest or with the most compartments, 38 or 56 types need more than one node at the default, instead of 41. The synapses of a type are the input and output synapses of all its cells.

The 64 cell types of Lappalainen et al. (2024) were matched to ours by name, with the names of Nern et al. (2025) where FlyWire names a type differently. We also took their lamina amacrine cell (Am) to be Lai, and their TmY9 to be the two types into which FlyWire divides it. Of their types, 12 have no counterpart in our sample (R1, R2, R3, R4, R5, R6, R7, R8, Mi3, Mi11, Mi12 and Tm28; the photoreceptors are not in the sample). The numbers of that model are quoted from the publication. The types that flyvis release v0 divides were matched in the same way, by the names of Nern et al. (2025). Its numbers are quoted from its model card of 18 November 2026 with the permission of the authors (Z. Stefanidi, L. Ulmer, I. Omolayo, B. Kim, N. Klapoetke, J. K. Lappalainen, M. McGill, B. Bagi, B. Nguyen, F. Pei, A. Nern, S. C. Turaga and J. H. Macke, in preparation). The release is preliminary, and its test and its list of divided types may still change. Table S7 lists the types with several compartments and whether the release divides them.

### Electrical compartments and current injection

Figure S1 shows the compartments as given by the Compartments tab of the Neuron Biophysics page of Codex. For a piece of the cell we take the mean of *R_jk_*/*R_jj_* over all pairs of an input synapse *j* and an output synapse *k* of the piece. The piece is one compartment at a threshold *t* if this mean is at least *t*, or if the piece has no such pair. The ratios are those of the intact cell, because cutting only groups the synapses and does not change the model. A piece whose mean is below *t* is cut in two at one edge of its skeleton. Among the edges that leave synapses on both sides, the cut is made at the one that leaves the highest mean over the synapse pairs that stay together. Each of the two pieces is then tested in the same way. Because a piece without a pair of an input and an output synapse also counts as a compartment, the number of compartments is not the number of output signals of a cell. The place of a cut does not depend on *t*, so the compartments at a higher threshold lie within those at a lower one. The division proceeds cut by cut and is not guaranteed to give the fewest pieces. On a tree, *R_jk_*/*R_jj_* is the product of the voltage ratios across the edges of the path from *j* to *k*, and two passes over the tree give these ratios for all edges.

We used *t* = 1/e. The HSE-cell and the CT1-cell had 1 and 23 compartments at *t* = 0.2, and 1 and 337 at *t* = 0.5. With *t* = 1/e they had 12 and 262 compartments at 0.25 times *R*_m_, and 1 and 54 at 4 times *R*_m_. CT1 has terminals in each of the 796 columns, so a compartment contains several terminals at *t* = 1/e. The criterion is a mean over the pairs of synapses of a piece and says nothing about the region that a single injection keeps above 1/e, which can be smaller or larger than a compartment. For Figure 1B we computed, for every input synapse of the cell, the mean voltage ratio to its output synapses, and injected the current at the synapse with the median value. The loss of an input synapse on node *j* in Figure 2B is 1 − Σ*_k_ b_k_ R_jk_*/*R_jj_*, so that its mean over the input synapses is Λ (Equation 4).

### Robustness of the electrical measures

We repeated the electrical measures under other assumptions for the 1,068 cells of the right optic lobe and of the giant types (type medians of the giants in Table S2). The membrane resistance was set to *R*_m_ = 10, 4, 2 and 1 kΩ cm², with all else unchanged. Synaptic load was modeled as a conductance of 1 or 10 pS per input synapse, added to the leak conductance of its skeleton node at the default membrane resistance, while κ remained weighted by membrane area. To test the radii, we gave every skeleton node with a radius below 0.25 µm half or twice its radius.

The dependence on frequency was computed with the membrane capacitance of the model (1 µF cm⁻²). The admittance of a node at the frequency ν is its leak conductance plus 2πiν times its capacitance. The two passes over the tree that give the coupling across every edge (Efficient computation and availability) then run on complex numbers. The magnitude of the coupling between two nodes is the product of the magnitudes across the edges of their path, and κ is computed from these magnitudes as at steady state. At ν = 0 this reproduces the κ of the steady-state calculation. In an infinite cylinder the same admittance gives the length constant λ(ν) = λ(0) √(2 / [1 + √(1 + (2πντ)²)]), with τ = *R*_m_*C*_m_ the membrane time constant. This length constant falls to half of its steady-state value at ν = √48 / (2πτ), about 1.1/τ.

The electrical footprint of an input synapse is the connected set of skeleton nodes at which a steady voltage change at the synapse arrives with at least 1/e of its amplitude. The fraction that arrives at a node is the product of the voltage ratios across the edges, as for the compartments. We computed the footprint for 30 randomly drawn input synapses of a cell (for all, if the cell has fewer). For each footprint we took the path distance within which 90% of its nodes lie, the fraction of the cable that it covers, and the fraction of the output synapses of the cell at its nodes. We report the medians of these values over the synapses, at the default membrane resistance and at 4 kΩ cm². To find the membrane resistance at which Mi1 loses half of the voltage between its input and output synapses, we interpolated on a logarithmic axis between the values computed.

The giants by a rule are the optic lobe types with at most two cells per optic lobe and at least 15 mm of cable (type medians). The families of giant types are the HS, VS, CH, LPi, Li, Sm and Pm types of Table S1, each as one family, and every other type is on its own. The permutation tests of the comparison with recordings were also corrected for multiple testing by the method of Holm.

### A second set of skeletons

The skeletons used throughout were made from the cell meshes. As a check on the reconstruction, we computed every measure again for all cells of the study on skeletons made from the voxels of the segmentation (Kimimaro, Silversmith et al., 2021; stored with the FlyWire 783 segmentation). The two sets differ. In the median optic lobe cell the segmentation-based skeleton has about 17% less cable and neurites about 27% thinner, and κ of a cell changes by a median of 0.05 (ρ = 0.92 between the two sets over the 1,017 cells of the right optic lobe). The main results nevertheless hold with either set. Across the 228 types, κ and Λ correlate at ρ = 0.98 with the mesh-based and 0.97 with the segmentation-based skeletons. The size rule fits equally well (*R*^2^ = 0.92 with either set), and *L*_0_ is 2.7 mm with the mesh-based and 2.0 mm with the segmentation-based skeletons, which have less cable. The order of the types holds across the membrane resistances (ρ = 0.997 and 0.995 with the two sets, between 0.25 and 4 times the default), and the male optic lobe replicates the female one (ρ = 0.94 and 0.91). Two results are weaker with the segmentation-based skeletons. These are the agreement between the left and the right optic lobe (κ, ρ = 0.88 compared with 0.99) and the relation between neurite diameter and κ beyond size among the giant cells. Individual giant cells also change markedly (H1: κ = 0.48 compared with 0.70). On inspection of cells of various sizes, the mesh-based skeletons followed the neurites more accurately. All measures reported elsewhere in this paper are therefore on the mesh-based skeletons, after the repair of their broken branches (Passive model).

### Anatomical measures

The segregation index follows Schneider-Mizell et al. (2016). The arbor is split at the edge that the most input–output paths cross, with the one difference that we count the paths in both directions, whereas these authors count the paths from proximal inputs to distal outputs. The index is one minus the synapse-weighted entropy of the output fraction in the two parts, relative to that of the whole cell.

The relative minimum cut is the smallest number of skeleton edges whose removal leaves no piece with both inputs and outputs, divided by the smaller of the two synapse counts.

We quantified the spatial mixing of input and output synapses from all pairs of synapses of a cell, pooled over the cell and not averaged over branches. *N*_all_(*s*) is the number of pairs whose path distance along the skeleton is less than *s*, and *N*_in–out_(*s*) the number of those that consist of one input and one output synapse. Their ratio is the fraction of mixed pairs within the distance *s*:

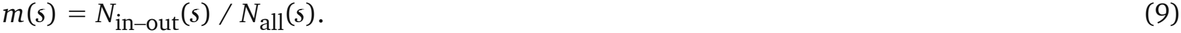

This fraction was normalized by the fraction expected when the labels input and output are randomly reassigned to the same synaptic locations, with the numbers *n*_in_ and *n*_out_ of input and output synapses unchanged. With *n* = *n*_in_ + *n*_out_, the mixing index is

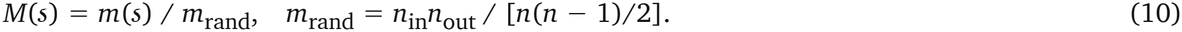

A mixing index of 1 indicates mixing at the level expected by chance, and values below or above 1 indicate less or more mixing. An index of 0.8 thus means 80% of the mixing expected by chance, not that 80% of the pairs are mixed. The index is related to the multitype *K*-function of point patterns on dendrite networks (Baddeley et al., 2014). The mixing length is the smallest path distance at which the mixing index reaches 0.8:

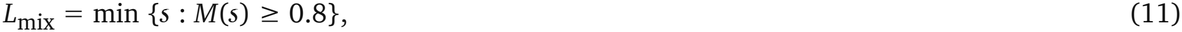

with *s* on a logarithmic grid from 1 µm to 1 mm with 20 steps per decade (1 mm if the level is never reached). *M*(*s*) was not evaluated for fewer than 20 pairs within *s*, and for cells with more than 2,000 synapses we drew a random subsample of that number, keeping the ratio of inputs to outputs. The level is a convention, and other levels are compared in Supplementary Note 1. We include only the synapses of cell pairs connected by at least 5 synapses and count an output synapse once per partner. The mixing index at the shortest distances and the relative minimum cut may therefore reflect synapse density as well as arrangement.

The equivalent diameter is the surface area of the cell divided by π times the cable length of the skeleton. Unlike κ, it does not depend on the skeleton radii, with which it correlates at ρ = 0.89 across the giant cell types.

### Statistics

The unit of analysis is the cell type unless stated otherwise, and correlations are Spearman’s ρ. By “given size” we mean a partial rank correlation given log cable length and log synapse count (inputs plus outputs). It is computed by regressing the ranks linearly on the ranks of the controls and correlating the residuals. “κ beyond size” is the residual of the ranks of κ after the same regression. Intervals are 95% percentile intervals of 2,000 bootstrap resamples of the types, or of the units within each group for an AUC. The AUC is the probability that a unit of one group scores above a unit of the other, with ties counted as one half. Its two-sided *p* comes from all splits of the units into two groups of the same sizes, or from 20,000 random splits when there are more than 20,000. The *p* values are not corrected for the number of tests unless stated otherwise. To test a membrane resistance that differs between types, we gave each type at random its κ at 0.25, 1 or 4 times the default *R*_m_, and repeated the draw 2,000 times. Size-matched comparisons use the optic lobe types within a factor of 1.5 of the cable length of a type. Related cell types were treated as independent.

### Published physiology

Cell types were labeled from the measured signal alone (Table S3). A type is local when voltage differs between parts of the arbor or the calcium receptive field of a part is smaller than the arbor. It is pooling when responses are alike over the arbor or the receptive field is as wide as the arbor, and ambiguous when the evidence points both ways (Dm8a, Dm8b, Mi1 and Tm3). Mi1 and Tm3, for example, share one voltage waveform but differ in calcium between layers. The evidence for Y3, LPi09 and LPi11 can be read either way. By this rule they are local: Y3 by voltage, and LPi09 and LPi11 by the receptive fields of their boutons. The labels of Dm6, Dm15, Dm17, LPi15 and Sm27 (Cm17), which rest on passive models, were not used. Subtypes that a source does not distinguish form one unit: T4a to T4d; T5a to T5d; Dm3p (Dm3a), Dm3q (Dm3b) and Dm3v (Dm3c). The units of Table S4 are the local and pooling units labeled from voltage imaging or whole-cell recording, together with the projection neurons imaged by Hao et al. (2026). Voltage was recorded at one site in Lawf2, T4 and T5 (Tuthill et al., 2014; Gruntman et al., 2018; Groschner et al., 2022; Wienecke et al., 2018), and at several sites of the arbor in the others. The Dm types predicted to normalize by pooling and the candidate normalizers were read from the figures of Seung (2024b). Values quoted from Yang et al. (2016) and Seung (2025) were read from their figures and text and are approximate.

### Efficient computation and availability

All computations use the fact that a skeleton is a tree, and none builds the matrix of transfer resistances, which would have more than 10^11^ entries for the CT1-cell. (1) Solving the cable equations. The conductance matrix of a tree has one off-diagonal entry per edge, so it is solved by Gaussian elimination from the branch tips to the root and back-substitution, without fill-in and in time linear in the number of nodes (Hines, 1984). One factorization gives the voltages for any injected current, and for a time course the system is solved again at every backward Euler step. (2) Voltage ratios from two passes. The fraction of a steady voltage change that crosses an edge depends only on the conductance to ground of what lies beyond it. One pass from the tips and one from the root give this conductance, the input resistance of every node and the voltage ratio across every edge in both directions. The voltage ratio between any two points is the product of the ratios along the path between them. (3) Sums over pairs without visiting the pairs. Because voltage ratios and couplings multiply along a path, a sum over all pairs of sites (or of an input and an output synapse) factors through the nodes of the tree and is obtained in one pass. (4) The multi-output share. It needs only the largest singular value of the coupling between inputs and outputs, found by Lanczos iteration, and the sum of all squared singular values, which is such a sum over pairs. (5) Electrical compartments. Only the nodes with synapses and the branch points between them are kept, and stretches without synapses collapse into one edge. The place of a cut does not depend on the threshold, so the cuts are computed once and the compartments at any threshold are read from them. After a cut only the nodes above it are updated. For the CT1-cell of Figure 1 the compartments at all thresholds take about 2.3 s. (6) Synapse assignment. Synapses are assigned to their nearest skeleton node with a spatial grid.

The model is part of Codex and available as source code (github.com/murthylab/c18n). For the CT1-cell of Figure 1, computing the measures of this study on the whole skeleton took 3 s at one membrane resistance on a laptop. The 2,923 cells of all samples of this study (a cell that belongs to two samples is counted twice) took 28 min with 8 processes, including the download. The Neuron Biophysics page of Codex finds the electrical compartments on the whole skeleton, but draws its maps and time courses from skeletons reduced to at most 3,000 nodes. The reduction keeps nodes at regular intervals, at branch tips and where kept paths merge. The membrane of a removed node is added to its nearest kept ancestor, and the axial resistances between kept nodes are added in series. For the CT1-cell the reduction, the transfer resistances and a 200-ms time course took 0.26, 0.25 and 0.35 s. Seung (2025) solved voxel grids of 2 to 38 million nodes for three cells by Cholesky decomposition, the larger ones with 256 GB of memory.

## Use of AI tools

The study was conceived and designed by the authors, who also chose the analyses and interpreted the results. Under the direction of the authors, an AI assistant (Claude, Anthropic) was used as a tool to help write and test analysis code, to run analyses, to edit and proofread the manuscript and to check citations. The authors verified the code, the numbers and the text, and take full responsibility for the content. All results are computed from published connectome data by the code released with this paper.

## Acknowledgments

We thank the FlyWire Consortium, led by the Murthy and Seung laboratories at Princeton University, for the FAFB reconstruction and for the resources and tools that come with it, among them FlyWire Codex. We thank Sebastian Seung and Mala Murthy for valuable discussions and for comments and suggestions on the manuscript, and Jakob Macke, Srinivas Turaga and their coauthors for sharing flyvis release v0 before its publication. Most of this work was done during the fly vision program at the Institute for Advanced Study, Princeton. We thank its organizers, Sebastian Seung and Mikhail (Misha) Tsodyks, and its participants. The program is supported by the Simons Foundation. A.M. was supported by the US BRAIN Initiative (grants MH117815, MH129268 and U24 NS126935 to Mala Murthy and Sebastian Seung).

## Supplementary Figures

**Figure S1.**
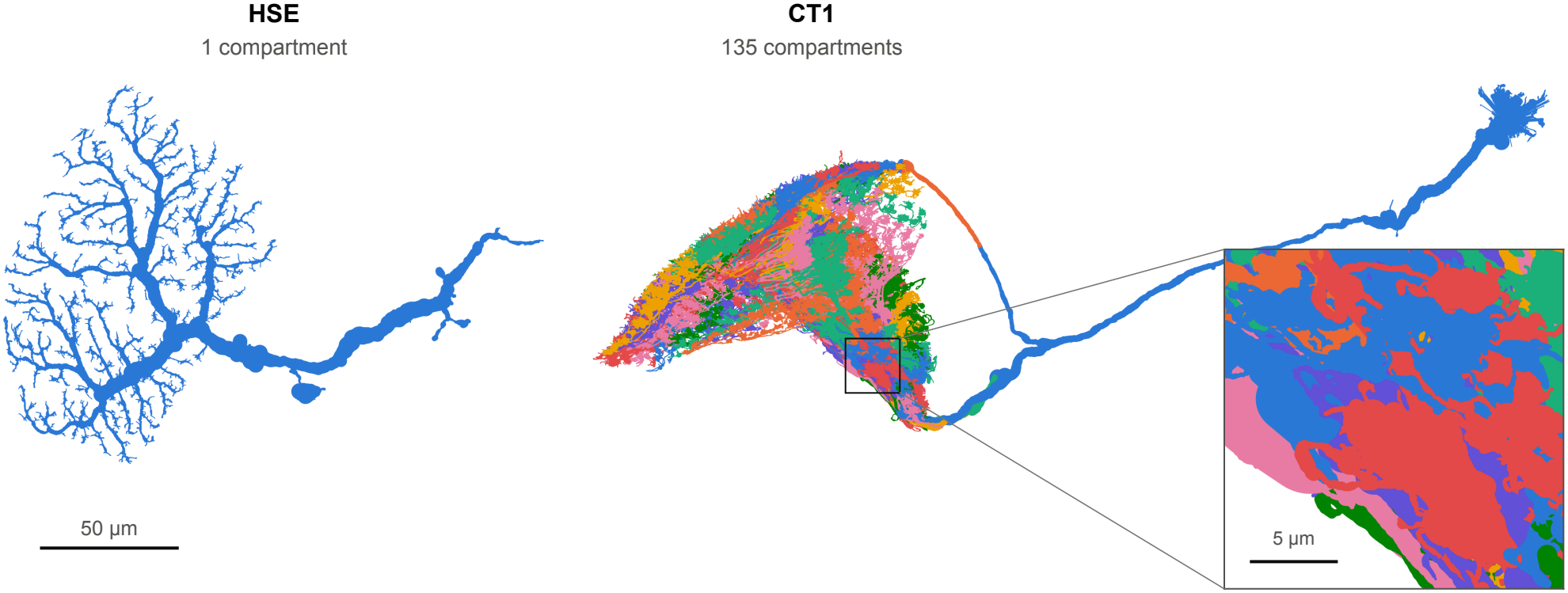
Electrical compartments of the two example cells. Connected parts of the cells of Figure 1 within which, on average, at least 1/e of the voltage at an input synapse arrives at an output synapse. Colors only distinguish neighboring compartments and are unrelated to the colors of the other figures. The enlarged view shows the region of Figure 1B, with every neurite that lies inside its box in the overview. The compartments were computed on the whole skeleton, at the default membrane resistance.

**Figure S2.**
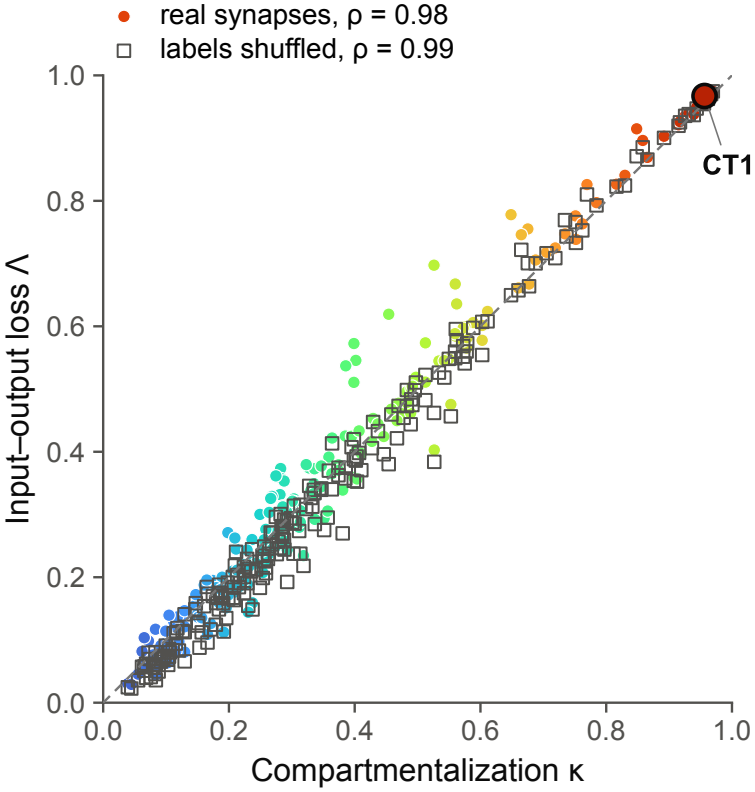
The two electrical measures are closely related across cell types. Input–output loss Λ against compartmentalization κ for the 228 intrinsic cell types of the right optic lobe (medians of up to 5 cells per type). Circles: the real synapses. Open gray squares: the labels input and output shuffled over the same synapses (exact mean over all assignments). The color of a circle shows its κ on the color scale of Figure 1B. Ringed and named in bold: CT1. Dashed line: Λ = κ. ρ, Spearman correlation.

**Figure S3.**
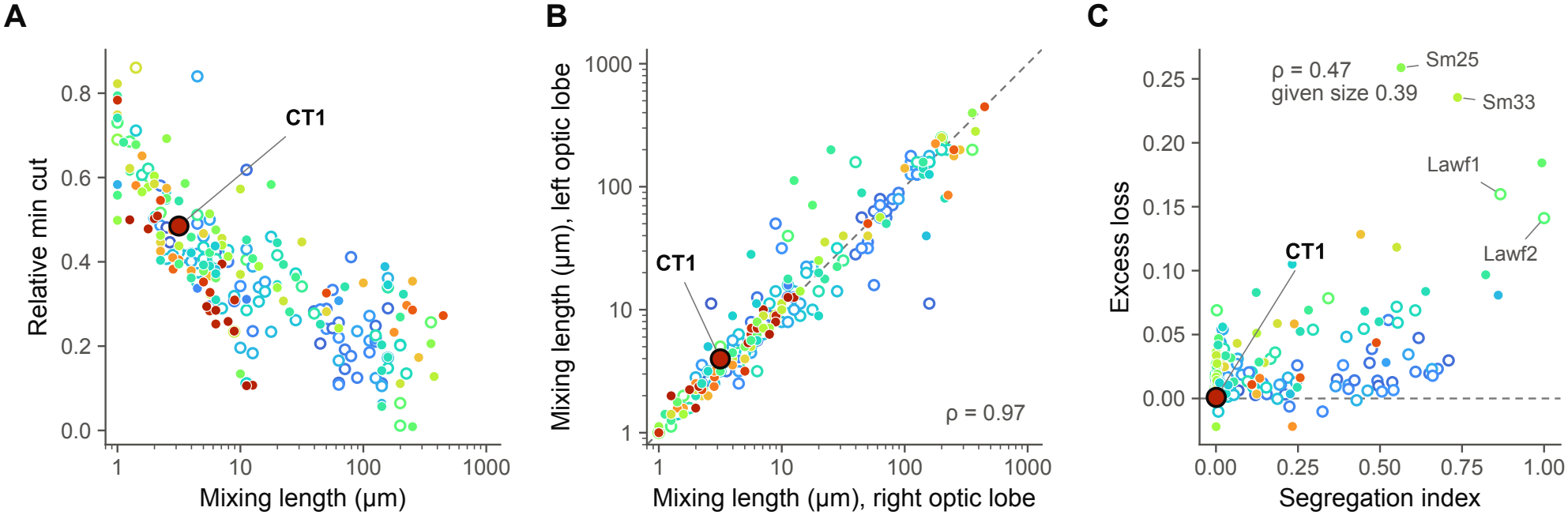
The mixing length, other anatomical measures and the excess loss. Symbols and colors as in Figure 3D. (A) Relative minimum cut against mixing length. (B) Mixing length in the left against the right optic lobe (226 types). Dashed line: equal values. (C) Excess loss (Λ minus its value with shuffled labels) against the segregation index. The largest values are Sm25 (Cm23), 0.26; Sm33 (Cm25), 0.24; Lawf1, 0.16; Lawf2, 0.14. Given size, partial ρ given log cable length and log synapse count.

**Figure S4.**
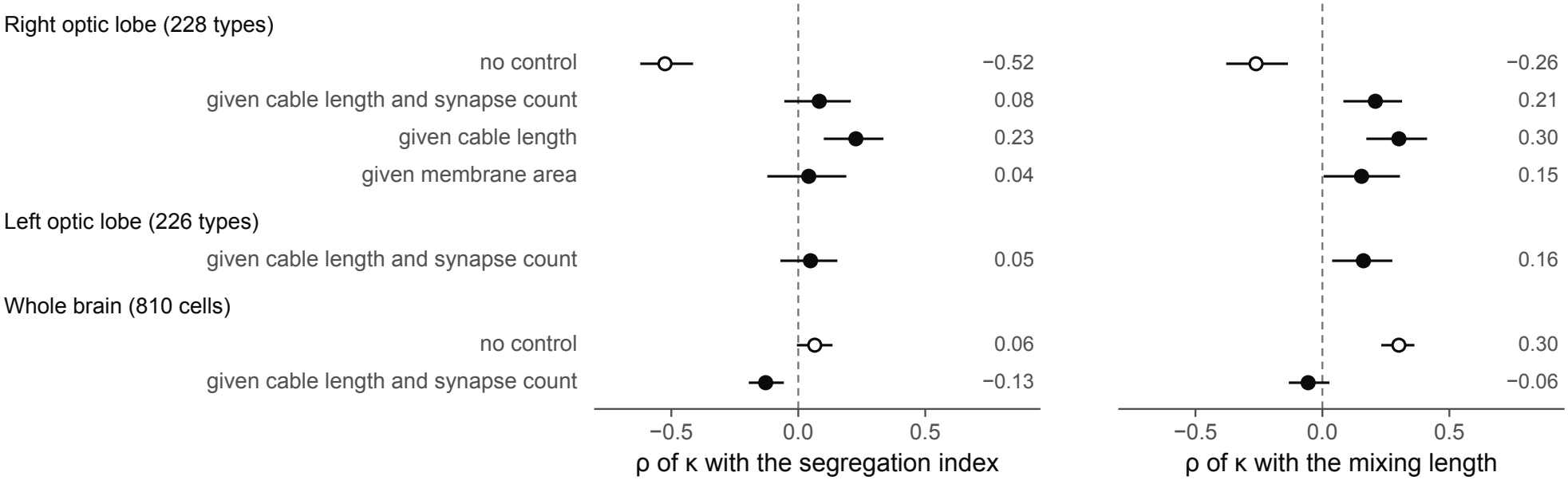
Compartmentalization against intermingling with size held constant. Spearman correlation of κ with the segregation index (left) and with the mixing length (right), without control (open) and as partial correlation given the stated controls (filled), for each sample. Bars, 95% bootstrap intervals; numbers, estimates. Negative values: more compartmentalized types or cells are more intermingled.

**Figure S5.**
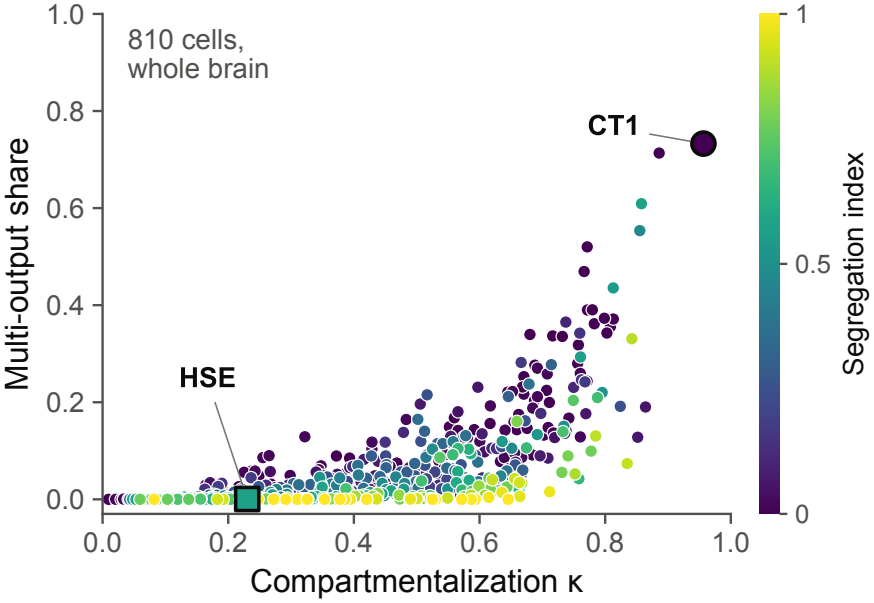
The multi-output share needs both properties. Multi-output share against κ for the 810 cells of the whole-brain sample, colored by their segregation index on a scale from violet (0) to yellow (1). Ringed and named: the two example cells of Figures 1 and 2. Default membrane resistance.

**Figure S6.**
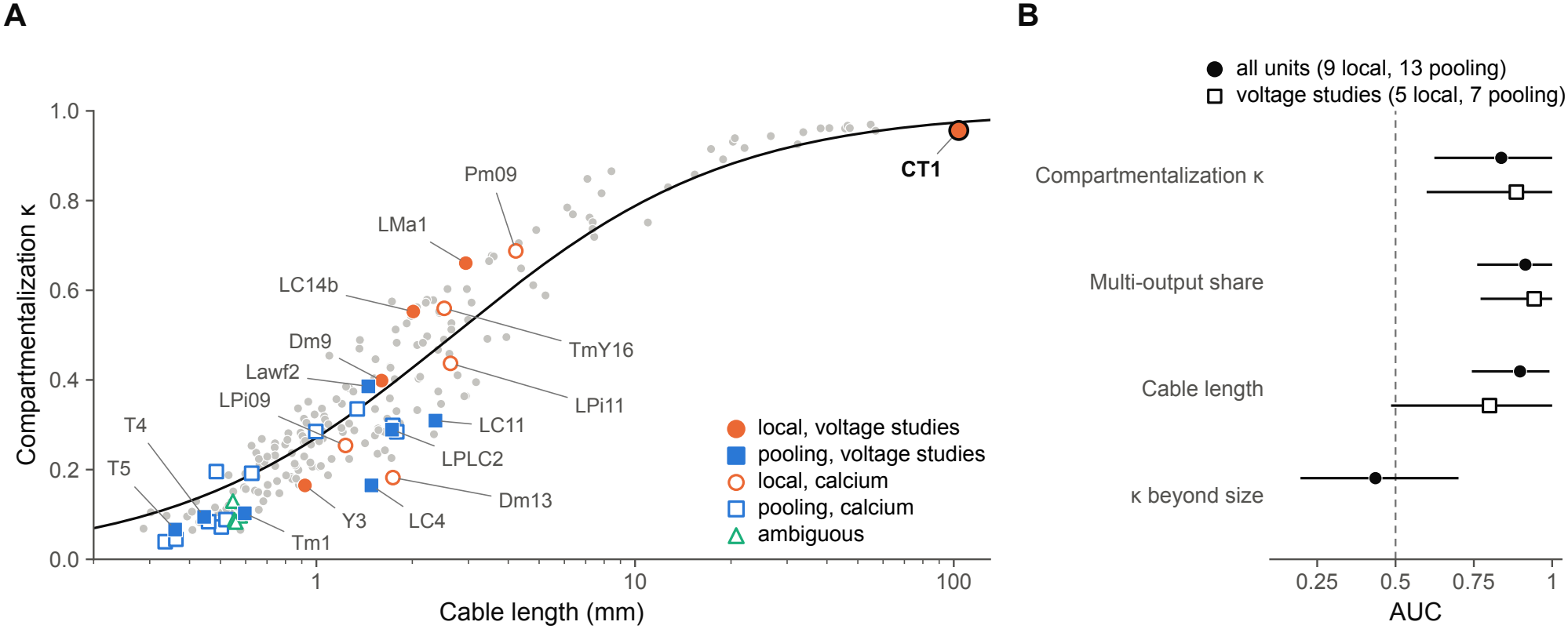
Cell types with published physiology on the size rule. (A) Compartmentalization κ against cable length for the types of the right optic lobe (gray dots) and the size rule (curve; Figure 4A). Filled symbols: the units labeled from studies with voltage recordings (Table S4). Open colored symbols: types labeled from calcium imaging, and types with ambiguous evidence (Table S3). The units of Table S4 and the types labeled local are named. Ringed: CT1, the example cell of Figures 1 and 2. (B) Area under the ROC curve (AUC) of four scores for the separation of local from pooling units, among all units and among those of Table S4. Bars, 95% bootstrap intervals; dashed line, chance. κ beyond size: rank residual of κ given log cable length and log synapse count, defined for optic lobe types only.

## Supplementary notes

### Note 1. The mixing length, other anatomical measures and cell size

Across the optic lobe types the mixing length agrees with two other anatomical measures. For these comparisons we hold cell size constant, and “given size” denotes a partial correlation given cable length and synapse count (Methods). Given size, the mixing length increases with the segregation index (ρ = 0.73; 95% CI 0.63 to 0.81; Figure 3D) and decreases with the relative minimum cut (ρ = −0.81; 95% CI −0.86 to −0.76; Figure S3A). This measure is the number of cuts needed to separate all inputs from all outputs relative to the number of synapses, and it is high when inputs and outputs alternate at the finest scale. Among the 120 wide-field types, which the mixing length separates (Results), the segregation index spans 0.000 to 0.30 (10th to 90th percentile). Synapse positions also matter electrically where a cell is polarized. The excess loss is the amount by which the input–output loss Λ exceeds its value with shuffled synapse labels (Figure S2). Given size, it increases with the segregation index (ρ = 0.39; 95% CI 0.25 to 0.51; Figure S3C).

The optic lobe cell types with the most cable are both compartmentalized and intermingled (Results; κ against segregation index, ρ = −0.52), and size alone produces this pattern. With size held constant, κ shows no consistent association with the segregation index (Figure S4). The partial correlation is 0.08 (95% CI −0.06 to 0.21) in the right optic lobe and −0.13 (−0.20 to −0.06) in the whole-brain sample of 810 cells (Methods). With the mixing length it is weakly positive in both optic lobes (0.21 and 0.16) and absent in the whole-brain sample (−0.06). This does not contradict the hypothesis, which requires both properties for local processing but does not require that the two occur together.

Reading the mixing length at the level of 0.8 is a convention. Read at 0.6, 0.7 and 0.9, the mixing length keeps the order of the optic lobe types (ρ = 0.96, 0.98 and 0.97 with the mixing length at 0.8). The two designs of giant neurons remain distinct at 0.7 and 0.9, by more than tenfold at 0.7 and more than fivefold at 0.9. At these two levels the mixing length is at most 11 and 50 µm in the amacrine-like types and at least 147 and 267 µm in the HS and VS types. The level of 0.6 is reached within a few micrometers in some polarized cells. The mixing length of the HS and VS types then ranges from 1 to 316 µm, so this level is too low to separate the designs.

The size rule uses cable length, but the reconstruction also gives the surface area and the volume of each cell, and we asked whether these predict κ better. Used alone in the rule of Equation 7, cable length fits κ of the 228 optic lobe types with *R*^2^ = 0.92, area with 0.87 and volume with 0.79. To consider the three together, we regressed logit κ on their logarithms by least squares and computed *R*^2^ for κ. Across the optic lobe types it is 0.93 with cable length alone and 0.94 with all three, and across the 31 giant types it is 0.94 and 0.99. Area and volume thus add little where the neurites of the cells are alike in thickness, and much where they are not. The same fit in terms of the cable length *L* and the equivalent diameter *d* (Methods) gives exponents of 1.16 and −0.67 across the optic lobe types. For a long unbranched cable the input resistance is proportional to *d*^−3/2^, so *L*_0_ of Equation 7 grows with the square root of *d*, as the length constant does. The exponents would then be 1 and −0.5. Among the giant types the exponents are 1.09 and −2.18, so there κ falls with thickness more steeply than in a uniform cable.

### Note 2. Membrane resistance, neurite radius, frequency and synaptic load

The electrical measures depend on the membrane resistance, which the model takes as the same in all cells and which has not been calibrated against recordings. A higher resistance makes the membrane less leaky, so voltage spreads further and every cell becomes more compact. We repeated the analysis at 0.25 and at 4 times the default (*R*_m_ = 20 kΩ cm^2^, *R*_i_ = 200 Ω cm). The size rule keeps its form, and *L*_0_ increases with the resistance, but less than proportionally (0.90, 2.7 and 9.6 mm; Figure 4A). The number of cell types on either side of a fixed cut-off changes strongly. At 0.25, 1 and 4 times the default, κ exceeds 0.5 in 144, 59 and 26 of the 228 optic lobe types, and the multi-output share is at least 0.05 in 144, 69 and 29 of them. Among 200 randomly drawn cells of the whole brain, the share is at least 0.05 in 100, 27 and 1. The two cut-offs, 0.5 and 0.05, are conventions.

Under a common change of *R*_m_ the order of the types by κ is preserved (ρ = 0.997 between the extremes), but not if *R*_m_ differs between types. When each type draws its *R*_m_ from the three values, the correlation with κ at the default falls to ρ = 0.76 (95% interval 0.71 to 0.80). The two designs nevertheless remain distinct over this 16-fold range, with shares of at least 0.27 in the amacrine-like giants at 4 times the default and of at most 0.05 in the HS- and VS-cells at 0.25 times the default. Four of the five types between the designs cross the cut-off within this range. The shares of DCH, VCH, H1 and H2 are at most 0.03 at 4 times the default and 0.36 to 0.66 at 0.25 times the default, whereas the share of HST stays low, at most 0.05 at the three values. The Dm types that Seung (2024b) predicted to normalize their targets by pooling cross the cut-off as well. Of these 11 types, 4, 8 and 11 have a share below 0.05 at 0.25, 1 and 4 times the default (Table S6).

Three published estimates place the membrane resistance below the default, and two other sources bracket or exceed it. At steady state the spread of voltage in a neurite of a given diameter depends on the membrane and axial resistance only through their ratio. We therefore give each estimate as the membrane resistance that has the same ratio at our *R*_i_ of 200 Ω cm. First, our ratio (*R*_m_/(4*R*_i_) = 25 cm) is 5 times that of the model that reproduces the isolation of CT1 terminals (Meier and Borst, 2019), so that model corresponds to 4 kΩ cm². Second, in Mi1 the default model loses 9% of the voltage between input and output synapses, whereas its measured voltage responses fall by about half between its input layer and its distal layers (Yang et al., 2016). The model loses half at 1.8 kΩ cm². Third, passive models fitted to recordings of the HS- and VS-cells of the blowfly have a membrane resistance of 2 kΩ cm² at an axial resistance of 40 Ω cm (Borst and Haag, 1996; Dan et al., 2018), which corresponds to 10 kΩ cm². These three estimates span 2 to 10 kΩ cm², whereas the other two sources are not consistently below the default. The fits to three antennal lobe projection neurons from which the default is taken correspond to 10, 40 and 16 kΩ cm² (Gouwens and Wilson, 2009) and so lie on both sides of it. The parameters calibrated on the input resistance of T4 (28 kΩ cm² at 150 Ω cm) correspond to 37 kΩ cm² (Groschner et al., 2022). All estimates together span about 2 to 40 kΩ cm², and they show no order by the diameter of the neurites.

We therefore repeated the electrical measures at 10, 4, 2 and 1 kΩ cm² for the 1,068 cells of the right optic lobe and of the giant types (Table S2). The order of the optic lobe types by κ is preserved (Results), but κ exceeds 0.5 in 162 and 191 of the 228 types at 4 and 2 kΩ cm², compared with 59 at the default. The HS and VS types have κ of 0.23 to 0.41 and multi-output shares of at most 0.019 at 10 kΩ cm², the value fitted to tangential cells, so each is still one unit. At 2 kΩ cm² the HS- and VS-cells are no longer one unit by the cut-off of 0.05 (shares in the Results). Their κ is then 0.53 to 0.70, and one output signal accounts for 82% to 95% of the coupling between their inputs and outputs. At the lowest value, 1 kΩ cm², the amacrine-like giants have shares of 0.92 to 0.98 and the HS- and VS-cells have shares of 0.09 to 0.36. What holds at every membrane resistance from 1 to 80 kΩ cm² is therefore the contrast between the designs and the order of the cells.

Signals that change within the membrane time constant spread less than a steady voltage. We computed κ from the magnitude of the coupling at 10 and at 50 Hz (Methods). At 10 Hz it hardly changes (κ above 0.5 in 73 types), whereas at 50 Hz it is higher in all cells and exceeds 0.5 in 143 optic lobe types. It is then 0.33 to 0.56 in the HS and VS types, 0.82 to 0.92 in the types between the designs and 0.96 to 0.99 in the amacrine-like giants. The order of the types is preserved (ρ = 0.997 between 50 Hz and the steady state).

Open synaptic channels add to the membrane conductance, and more so where a cell receives many synapses. We added a time-averaged conductance of 1 or 10 pS at every input synapse of a cell, which amounts to 33% or 83% of the total membrane conductance of the median optic lobe type. The effect resembles that of a lower membrane resistance. At 1 pS the HS and VS types remain one unit (shares of at most 0.017). At 10 pS (shares in the Results) κ exceeds 0.5 in 151 optic lobe types, and the order of the types by κ changes little (ρ = 0.93).

The radii of thin neurites are the least certain input of the model (Discussion). We therefore halved and doubled every skeleton radius below 0.25 µm. The nodes with such radii make up 83% of the cable of the median optic lobe type. The order of the types by κ hardly changes (ρ = 0.996 and 0.990 with the unchanged model), and the size rule keeps its form (*L*_0_ = 1.3 and 4.7 mm; *R*^2^ = 0.89 and 0.95). The two groups of giants remain distinct (Results; Table S2).

### Note 3. Units with voltage recordings, and types that the model misses

The studies with voltage recordings allow a second comparison (Table S4). Of the 22 units, 8 rest on voltage recordings. The four projection neuron types imaged by Hao et al. (2026) are not intrinsic to the optic lobe, and with them there are 12 units, five local (CT1 among them) and seven pooling. κ distinguishes the two groups (AUC = 0.89; 95% CI 0.60 to 1.00; exact permutation *p* = 0.03), as does the multi-output share (0.94; 0.77 to 1.00; *p* = 0.01). Cable length gives 0.80 (0.49 to 1.00; *p* = 0.11), but the intervals overlap.

In nine of these 12 units (five local, four pooling), voltage was compared between sites of the arbor. Lawf2, T4 and T5 were recorded at one site, and their wide receptive fields or linear summation support pooling without a measurement across the arbor. Among the nine units alone, κ gives AUC = 0.85 (95% CI 0.55 to 1.00; *p* = 0.11) and cable length gives 0.70 (0.30 to 1.00; *p* = 0.41), but these are too few units to tell the two scores apart. After Holm correction of the 13 permutation tests of this comparison, cable length and the multi-output share still separate the labeled units (*p* = 0.013 and *p* = 0.0072), and κ shows a trend (*p* = 0.069). None of the comparisons among the units with voltage recordings remains significant.

Several types with local signals are compact or have a single output signal in the model. The first is Y3, whose arbors differ in voltage as much as those of LMa1 in the recordings of Hao et al. (2026), with medians of the Electrical Uniformity Index of 0.76 and 0.74. The model does not reproduce this. Its analog of the index (Methods) gives 0.89 and 0.51, so it differs from the measured index in both types, in opposite directions. These values are for the whole cell, whereas the recordings compare arbors. We therefore also computed the analog between the arbors of a cell in different neuropils. We took every ordered pair of neuropils in which the cell has at least 20 synapses. For such a pair, *A* is the mean fraction of a voltage change at an input synapse in the first neuropil that arrives at the synapses in the second, and the analog is 2*A*/(1 + *A*) (type medians over the pairs). For Y3 it is 0.81 to 0.90, near the whole-cell value and above the measured 0.76, so compared either way the model makes Y3 somewhat more uniform than the recording. For LMa1 it is 0.11 to 0.16, far below the whole-cell value and the measured 0.74. The model thus isolates the arbors of LMa1 in the medulla and the lobula from each other. Responses to a stimulus that drives both arbors can be alike without the arbors being coupled (Discussion). This can explain a measured index above the analog, as in LMa1, but not one below it, as in Y3.

The second is Dm13 (Discussion), which is thick like the HS- and VS-cells (equivalent diameter 1.02 µm, rank 3 of 228). It is again among the most compact types for its cable length and synapse count in the male optic lobe (rank 2 of 221). Third, the multi-output share is below the cut-off of 0.05 in two of the five local units of Table S4 (LC14b, 0.01 and Y3, 0.01), and just above it in Dm9 (0.05).

### Note 4. Compartments and relaxation modes

Ziyin et al. (2026) counted compartments in a different way, as the number of relaxation modes of the passive cell that are slower than 1 ms. Their count uses the time course of the voltage and not the synapses, and their parameters differ from ours (*R*_m_ = 10 kΩ cm^2^ and *R*_i_ = 150 Ω cm; ours are 20 and 200). Our count uses the steady state and the positions of the input and output synapses. The two agree on the order of the cells and nearly on their ratio. CT1 has 75 slow modes, and 137 and 135 compartments in its two cells, whereas VCH has 10 slow modes, and 20 and 17 compartments. CT1 is thus 7.5 times more divided than VCH by their count and about seven times by ours. In their model VCH equilibrates essentially as one unit. By our count it is intermediate, with about 18 compartments, compared with one in the HS-cell and more than a hundred in CT1. Neither count is a fixed property of a cell, since one depends on the timescale and the other on the threshold and on the membrane resistance.

## Supplementary tables

**Table S1.** The giant cell types. Medians over all cells of both optic lobes. Equivalent diameter: surface area per unit cable length, divided by π. A mixing length above 1,000 µm means that the mixing index does not reach 0.8 within 1 mm. Janelia names (Nern et al., 2025) from the name mapping of Codex; *, the FlyWire name is also the Janelia name of another type; †, several FlyWire types map to this Janelia type.

| **Type** | **Janelia name** | **Cells** | **Cable (mm)** | **Equivalent diameter (µm)** | **κ** | **Multi-output share** | **Share at 0.25 × *R*<sub>m</sub>** | **Segregation index** | **Mixing length (µm)** |
|---|---|---|---|---|---|---|---|---|---|
| **Amacrine-like cells** |  |  |  |  |  |  |  |  |  |
| Li32 | Li32 | 2 | 46 | 0.57 | 0.97 | 0.91 | 0.95 | 0.00 | 1.6 |
| LPi15 | LPi21 | 2 | 53 | 0.64 | 0.97 | 0.89 | 0.94 | 0.00 | 12 |
| Sm42 | Cm34 | 2 | 46 | 0.58 | 0.96 | 0.86 | 0.94 | 0.00 | 7.1 |
| Pm14 | Pm12 | 4 | 34 | 0.50 | 0.96 | 0.86 | 0.93 | 0.00 | 5.3 |
| Li31 | Li38* | 2 | 42 | 0.52 | 0.96 | 0.85 | 0.96 | 0.00 | 6.7 |
| Sm41 | Cm31b | 2 | 33 | 0.52 | 0.95 | 0.85 | 0.93 | 0.00 | 2.0 |
| Li30 | Li33* | 2 | 45 | 0.48 | 0.96 | 0.85 | 0.95 | 0.00 | 1.8 |
| LPi14 | LPi12* | 4 | 34 | 0.59 | 0.95 | 0.84 | 0.93 | 0.00 | 13 |
| Li33 | Li39* | 2 | 57 | 0.62 | 0.96 | 0.81 | 0.95 | 0.00 | 8.4 |
| Pm13 | Pm13 | 3 | 18 | 0.47 | 0.93 | 0.81 | 0.91 | 0.00 | 7.1 |
| Sm40 | Cm31a | 4 | 19 | 0.49 | 0.93 | 0.76 | 0.88 | 0.00 | 2.2 |
| Am1 | Am1 | 2 | 56 | 0.57 | 0.96 | 0.76 | 0.92 | 0.00 | 8.5 |
| CT1 | CT1 | 2 | 102 | 0.79 | 0.95 | 0.70 | 0.91 | 0.00 | 3.6 |
| LPi13 | LPi4b | 2 | 29 | 0.58 | 0.92 | 0.70 | 0.89 | 0.00 | 6.0 |
| LPi12 | LPi2b* | 2 | 17 | 0.62 | 0.89 | 0.63 | 0.81 | 0.00 | 4.1 |
| **Lobula plate tangential cells** |  |  |  |  |  |  |  |  |  |
| DCH | DCH | 2 | 17 | 0.71 | 0.77 | 0.22 | 0.66 | 0.00 | 2.4 |
| VCH | VCH | 2 | 18 | 0.70 | 0.77 | 0.15 | 0.58 | 0.01 | 2.1 |
| H2 | H2 | 2 | 14 | 0.82 | 0.59 | 0.09 | 0.42 | 0.58 | 708 |
| H1 | H1 | 2 | 10 | 0.77 | 0.70 | 0.07 | 0.36 | 0.94 | > 1,000 |
| HST | HST | 2 | 5.3 | 0.58 | 0.58 | 0.01 | 0.05 | 0.57 | 316 |
| HSS | HSS | 2 | 4.4 | 1.26 | 0.27 | 0.01 | 0.05 | 0.46 | 299 |
| VS1 | VS† | 2 | 5.5 | 1.25 | 0.28 | 0.00 | 0.05 | 0.35 | 376 |
| VS7 | VS† | 2 | 2.5 | 0.96 | 0.24 | 0.00 | 0.04 | 0.66 | 251 |
| VS3 | VS† | 2 | 3.8 | 1.26 | 0.20 | 0.00 | 0.03 | 0.47 | 316 |
| VS5 | VS† | 2 | 2.3 | 1.41 | 0.16 | 0.00 | 0.03 | 0.22 | 267 |
| VS2 | VS† | 2 | 5.2 | 1.18 | 0.23 | 0.00 | 0.03 | 0.52 | 355 |
| HSN | HSN | 2 | 4.6 | 1.23 | 0.23 | 0.00 | 0.02 | 0.38 | 336 |
| VS4 | VS† | 2 | 3.6 | 0.99 | 0.28 | 0.00 | 0.02 | 0.42 | 251 |
| VS6 | VS† | 2 | 2.1 | 1.40 | 0.14 | 0.00 | 0.01 | 0.43 | 299 |
| HSE | HSE | 2 | 5.4 | 1.16 | 0.22 | 0.00 | 0.01 | 0.55 | 316 |
| VS8 | VS† | 2 | 2.5 | 1.10 | 0.15 | 0.00 | 0.01 | 0.69 | 267 |

**Table S2.** The giant cell types under other assumptions. Medians over all cells of both optic lobes (Methods, Robustness of the electrical measures). κ and the multi-output share at membrane resistances of 20 (the default), 10 (share only), 4 and 2 kΩ cm^2^; the share with a conductance of 10 pS at every input synapse; κ at 50 Hz; and κ with the skeleton radii below 0.25 µm halved and doubled. The electrical footprint of an input synapse is given at the default membrane resistance, as the path distance within which 90% of it lies and as the fraction of the output synapses of the cell that it contains. Janelia names (Nern et al., 2025) from the name mapping of Codex; *, the FlyWire name is also the Janelia name of another type; †, several FlyWire types map to this Janelia type.

| **Type** | **Janelia name** | **κ** | **κ at 4** | **κ at 2** | **Share** | **Share at 10** | **Share at 4** | **Share at 2** | **Share, 10 pS** | **κ at 50 Hz** | **κ, thin × 0.5** | **κ, thin × 2** | **Footprint (µm)** | **Outputs in footprint** |
|---|---|---|---|---|---|---|---|---|---|---|---|---|---|---|
| **Amacrine-like cells** |  |  |  |  |  |  |  |  |  |  |  |  |  |  |
| Li32 | Li32 | 0.97 | 0.99 | 0.99 | 0.91 | 0.93 | 0.95 | 0.97 | 0.97 | 0.99 | 0.98 | 0.95 | 83 | 0.021 |
| LPi15 | LPi21 | 0.97 | 0.99 | 0.99 | 0.89 | 0.93 | 0.95 | 0.96 | 0.97 | 0.99 | 0.98 | 0.95 | 76 | 0.015 |
| Sm42 | Cm34 | 0.96 | 0.99 | 0.99 | 0.86 | 0.90 | 0.94 | 0.96 | 0.96 | 0.98 | 0.98 | 0.94 | 77 | 0.026 |
| Pm14 | Pm12 | 0.96 | 0.98 | 0.99 | 0.86 | 0.90 | 0.94 | 0.96 | 0.95 | 0.98 | 0.98 | 0.93 | 69 | 0.026 |
| Li31 | Li38* | 0.96 | 0.99 | 0.99 | 0.85 | 0.93 | 0.96 | 0.98 | 0.98 | 0.99 | 0.97 | 0.94 | 71 | 0.013 |
| Sm41 | Cm31b | 0.95 | 0.98 | 0.99 | 0.85 | 0.90 | 0.94 | 0.96 | 0.96 | 0.98 | 0.97 | 0.93 | 80 | 0.032 |
| Li30 | Li33* | 0.96 | 0.99 | 0.99 | 0.85 | 0.92 | 0.96 | 0.97 | 0.98 | 0.99 | 0.98 | 0.94 | 58 | 0.012 |
| LPi14 | LPi12* | 0.95 | 0.98 | 0.99 | 0.84 | 0.90 | 0.93 | 0.95 | 0.96 | 0.98 | 0.97 | 0.93 | 75 | 0.019 |
| Li33 | Li39* | 0.96 | 0.99 | 0.99 | 0.81 | 0.91 | 0.96 | 0.98 | 0.98 | 0.98 | 0.97 | 0.95 | 64 | 0.012 |
| Pm13 | Pm13 | 0.93 | 0.97 | 0.98 | 0.81 | 0.87 | 0.92 | 0.95 | 0.94 | 0.97 | 0.96 | 0.89 | 76 | 0.034 |
| Sm40 | Cm31a | 0.93 | 0.97 | 0.98 | 0.76 | 0.83 | 0.89 | 0.92 | 0.93 | 0.97 | 0.96 | 0.89 | 88 | 0.048 |
| Am1 | Am1 | 0.96 | 0.99 | 0.99 | 0.76 | 0.85 | 0.93 | 0.96 | 0.97 | 0.99 | 0.97 | 0.95 | 67 | 0.007 |
| CT1 | CT1 | 0.95 | 0.99 | 0.99 | 0.70 | 0.84 | 0.93 | 0.96 | 0.96 | 0.98 | 0.96 | 0.95 | 30 | 0.002 |
| LPi13 | LPi4b | 0.92 | 0.97 | 0.98 | 0.70 | 0.81 | 0.90 | 0.94 | 0.95 | 0.97 | 0.95 | 0.89 | 56 | 0.025 |
| LPi12 | LPi2b* | 0.89 | 0.96 | 0.97 | 0.63 | 0.73 | 0.83 | 0.88 | 0.91 | 0.96 | 0.94 | 0.86 | 74 | 0.079 |
| **Lobula plate tangential cells** |  |  |  |  |  |  |  |  |  |  |  |  |  |  |
| DCH | DCH | 0.77 | 0.92 | 0.95 | 0.22 | 0.44 | 0.71 | 0.84 | 0.88 | 0.92 | 0.82 | 0.76 | 56 | 0.027 |
| VCH | VCH | 0.77 | 0.92 | 0.95 | 0.15 | 0.34 | 0.65 | 0.82 | 0.87 | 0.92 | 0.83 | 0.75 | 44 | 0.024 |
| H2 | H2 | 0.59 | 0.83 | 0.89 | 0.09 | 0.23 | 0.48 | 0.56 | 0.27 | 0.82 | 0.61 | 0.60 | 117 | 0.068 |
| H1 | H1 | 0.70 | 0.87 | 0.92 | 0.07 | 0.21 | 0.41 | 0.54 | 0.29 | 0.87 | 0.72 | 0.70 | 105 | 0.005 |
| HST | HST | 0.58 | 0.83 | 0.89 | 0.01 | 0.02 | 0.07 | 0.13 | 0.05 | 0.82 | 0.64 | 0.57 | 113 | 0.002 |
| HSS | HSS | 0.27 | 0.56 | 0.68 | 0.01 | 0.02 | 0.07 | 0.17 | 0.09 | 0.53 | 0.31 | 0.28 | 235 | 1.000 |
| VS1 | VS† | 0.28 | 0.59 | 0.70 | 0.00 | 0.01 | 0.07 | 0.18 | 0.22 | 0.56 | 0.29 | 0.30 | 255 | 1.000 |
| VS7 | VS† | 0.24 | 0.53 | 0.65 | 0.00 | 0.01 | 0.05 | 0.08 | 0.05 | 0.49 | 0.30 | 0.22 | 208 | 1.000 |
| VS3 | VS† | 0.20 | 0.49 | 0.61 | 0.00 | 0.01 | 0.04 | 0.12 | 0.13 | 0.44 | 0.23 | 0.20 | 182 | 1.000 |
| VS5 | VS† | 0.16 | 0.43 | 0.56 | 0.00 | 0.01 | 0.04 | 0.12 | 0.08 | 0.38 | 0.19 | 0.16 | 208 | 1.000 |
| VS2 | VS† | 0.23 | 0.52 | 0.64 | 0.00 | 0.01 | 0.04 | 0.12 | 0.12 | 0.48 | 0.25 | 0.24 | 225 | 1.000 |
| HSN | HSN | 0.23 | 0.51 | 0.64 | 0.00 | 0.00 | 0.03 | 0.10 | 0.13 | 0.47 | 0.26 | 0.23 | 204 | 1.000 |
| VS4 | VS† | 0.28 | 0.55 | 0.66 | 0.00 | 0.00 | 0.03 | 0.09 | 0.07 | 0.51 | 0.28 | 0.29 | 186 | 1.000 |
| VS6 | VS† | 0.14 | 0.39 | 0.53 | 0.00 | 0.00 | 0.02 | 0.07 | 0.06 | 0.33 | 0.15 | 0.14 | 201 | 1.000 |
| HSE | HSE | 0.22 | 0.51 | 0.63 | 0.00 | 0.00 | 0.02 | 0.06 | 0.07 | 0.47 | 0.23 | 0.24 | 192 | 1.000 |
| VS8 | VS† | 0.15 | 0.42 | 0.55 | 0.00 | 0.00 | 0.01 | 0.05 | 0.05 | 0.36 | 0.18 | 0.16 | 195 | 1.000 |

**Table S3.** Published physiology used as labels. κ and cable length are medians of the right optic lobe. Dm8a and Dm8b carry the label of Dm8, which the sources do not split. ‡, local by the rule of this paper although the evidence can be read either way (Methods). Janelia names (Nern et al., 2025) from the name mapping of Codex; –, no counterpart; *, the FlyWire name is also the Janelia name of another type.

| **Label** | **Type** | **Janelia name** | **Evidence** | **κ** | **Cable (mm)** | **Source** |
|---|---|---|---|---|---|---|
| local | CT1 | CT1 | voltage | 0.96 | 104 | Hao et al., 2026; Meier and Borst, 2019 |
| local | Pm09 | Pm3 | calcium | 0.69 | 4.2 | Currier and Clandinin, 2025 |
| local | LMa1 | MeLo13 | voltage | 0.66 | 2.9 | Hao et al., 2026 |
| local‡ | LPi11 | LPi43 | calcium | 0.44 | 2.6 | Mauss et al., 2015; Ammer et al., 2023 |
| local | TmY16 | TmY16 | calcium | 0.56 | 2.5 | Currier and Clandinin, 2025 |
| local | Dm13 | Dm13 | calcium | 0.18 | 1.7 | Currier and Clandinin, 2025 |
| local | Dm9 | Dm9 | voltage | 0.40 | 1.6 | Hao et al., 2026 |
| local‡ | LPi09 | LPi34 | calcium | 0.25 | 1.2 | Mauss et al., 2015; Ammer et al., 2023 |
| local‡ | Y3 | Y3 | voltage | 0.16 | 0.92 | Hao et al., 2026 |
| ambiguous | Mi1 | Mi1 | voltage | 0.10 | 0.58 | Yang et al., 2016 |
| ambiguous | Dm8b | –* | calcium | 0.08 | 0.56 | Karuppudurai et al., 2014; Li et al., 2021 |
| ambiguous | Dm8a | –* | calcium | 0.09 | 0.55 | Karuppudurai et al., 2014; Li et al., 2021 |
| ambiguous | Tm3 | Tm3 | voltage | 0.13 | 0.55 | Yang et al., 2016 |
| pooling | Pm01 | Pm1 | calcium | 0.28 | 1.8 | Currier and Clandinin, 2025 |
| pooling | Pm02 | Pm5 | calcium | 0.30 | 1.7 | Currier and Clandinin, 2025 |
| pooling | Lawf2 | Lawf2 | voltage | 0.39 | 1.5 | Tuthill et al., 2014 |
| pooling | Dm12 | Dm12 | calcium | 0.34 | 1.3 | Gür et al., 2024 |
| pooling | TmY9q⊥ | TmY9a | calcium | 0.29 | 1.00 | Currier and Clandinin, 2025 |
| pooling | C3 | C3 | calcium | 0.19 | 0.63 | Henning et al., 2026 |
| pooling | Tm1 | Tm1 | voltage | 0.10 | 0.60 | Yang et al., 2016 |
| pooling | Mi4 | Mi4 | calcium | 0.09 | 0.52 | Strother et al., 2018 |
| pooling | L1 | L1 | calcium | 0.07 | 0.50 | Clark et al., 2011 |
| pooling | C2 | C2 | calcium | 0.20 | 0.49 | Henning et al., 2026 |
| pooling | Dm3p | Dm3a | calcium | 0.04 | 0.34 | Currier and Clandinin, 2025 |
| pooling | Dm3q | Dm3b | calcium | 0.04 | 0.36 | Currier and Clandinin, 2025 |
| pooling | Dm3v | Dm3c | calcium | 0.08 | 0.46 | Currier and Clandinin, 2025 |
| pooling | T4a | T4a | voltage | 0.09 | 0.45 | Gruntman et al., 2018; Groschner et al., 2022 |
| pooling | T4b | T4b | voltage | 0.08 | 0.43 | Gruntman et al., 2018; Groschner et al., 2022 |
| pooling | T4c | T4c | voltage | 0.10 | 0.45 | Gruntman et al., 2018; Groschner et al., 2022 |
| pooling | T4d | T4d | voltage | 0.10 | 0.46 | Gruntman et al., 2018; Groschner et al., 2022 |
| pooling | T5a | T5a | voltage | 0.06 | 0.34 | Wienecke et al., 2018 |
| pooling | T5b | T5b | voltage | 0.07 | 0.32 | Wienecke et al., 2018 |
| pooling | T5c | T5c | voltage | 0.08 | 0.37 | Wienecke et al., 2018 |
| pooling | T5d | T5d | voltage | 0.06 | 0.41 | Wienecke et al., 2018 |

**Table S4.** Units labeled from studies with voltage recordings. Units are cell types, or groups of subtypes that the source does not distinguish (T4, T5). Evidence: “several sites” means voltage imaged at several sites of the arbor and found to differ (local) or to be alike (pooling). “One site” means whole-cell recording or imaging at one site, with a receptive field as wide as the arbor or linear summation over it (pooling). κ, cable length and multi-output share at the default membrane resistance are medians of the right optic lobe, or of right-side cells for the projection neurons (LC4, LC11, LPLC2 and LC14b). For CT1 this is the one cell of the right optic lobe, whereas Table S1 and the text on the giant cells give the median of the two CT1-cells (102 mm; share 0.70).

| **Unit** | **Class** | **Evidence** | **κ** | **Cable (mm)** | **Multi-output share** | **Source** |
|---|---|---|---|---|---|---|
| CT1 | local | several sites | 0.96 | 104 | 0.73 | Hao et al., 2026; Meier and Borst, 2019 |
| LMa1 | local | several sites | 0.66 | 2.9 | 0.30 | Hao et al., 2026 |
| LC14b | local | several sites | 0.55 | 2.0 | 0.01 | Hao et al., 2026 |
| Dm9 | local | several sites | 0.40 | 1.6 | 0.05 | Hao et al., 2026 |
| Y3 | local | several sites | 0.16 | 0.92 | 0.01 | Hao et al., 2026 |
| Lawf2 | pooling | one site | 0.39 | 1.5 | 0.00 | Tuthill et al., 2014 |
| LC11 | pooling | several sites | 0.31 | 2.4 | 0.01 | Hao et al., 2026 |
| LPLC2 | pooling | several sites | 0.29 | 1.7 | 0.00 | Hao et al., 2026 |
| LC4 | pooling | several sites | 0.16 | 1.5 | 0.00 | Hao et al., 2026 |
| Tm1 | pooling | several sites | 0.10 | 0.60 | 0.00 | Yang et al., 2016 |
| T4 | pooling | one site | 0.09 | 0.44 | 0.00 | Gruntman et al., 2018; Groschner et al., 2022 |
| T5 | pooling | one site | 0.07 | 0.36 | 0.00 | Wienecke et al., 2018 |

**Table S5.** The three cells of Seung (2025) in our model. One cell each of Dm15, Dm6 and Dm17 (root IDs 720575940624368722, 720575940627980968 and 720575940639823413), at his two parameter sets, given as *R*_m_/(4*R*_i_) (at our *R*_i_, 0.8 and 0.2 times our *R*_m_). Rank-one error: his criterion, one minus the largest squared singular value of the transfer resistances between output and input synapses as a fraction of the sum of all squared singular values. Multi-output share: the same on the couplings (Methods). His verdicts are quoted from the text of the preprint.

| **Cell** | **Voxel model of Seung (2025)** | **Rank-one error, 20 cm** | **5 cm** | **Multi-output share, 20 cm** | **5 cm** | **κ, 20 cm** | **5 cm** |
|---|---|---|---|---|---|---|---|
| Dm15 | point neuron (error of 0.02 or less) | 0.000 | 0.002 | 0.000 | 0.002 | 0.081 | 0.239 |
| Dm6 | error of about 0.2 at 20 cm, much larger at 5 cm | 0.06 | 0.35 | 0.06 | 0.32 | 0.50 | 0.77 |
| Dm17 | not a point neuron with either set | 0.18 | 0.64 | 0.15 | 0.56 | 0.74 | 0.90 |

**Table S6.** Replications and robustness. ρ, Spearman correlation; given size, partial ρ given log cable length and log synapse count.

| **Statistic** | **Value** |
|---|---|
| κ against Λ with real, label-shuffled and uniform synapses, left optic lobe (226 types) | ρ = 0.98, 0.98, > 0.999 |
| The same, whole-brain sample (810 cells) | ρ = 0.97, 0.98, > 0.999 |
| κ against cable length, whole-brain sample (810 cells) | ρ = 0.93 |
| The same, its 200 cells drawn at random; its 166 cells of the central brain; within each of its 9 classes of at least 30 cells | ρ = 0.92; 0.94; 0.59 (motor neurons) to 0.95 |
| Left against right optic lobe, type medians | ρ = 0.99 (κ), 0.90 (excess loss), 0.97 (multi-output share), 0.97 (mixing length), 0.91 (segregation index), 0.93 (relative minimum cut) |
| κ in the male against the right optic lobe (221 types) | ρ = 0.94; 0.59 given the cable lengths in both datasets; lower in the male in 183 types (cause not examined) |
| Segregation index against relative minimum cut, given size | partial ρ = −0.58 |
| κ against the segregation index given size, within the 9 super-classes of the whole-brain sample with at least 30 cells | partial ρ from −0.17 to 0.22 |
| Size and the raw association in the optic lobe | 84 compartmentalized and intermingled against 84 compact and polarized types (split at the medians of κ and of the segregation index): AUC of cable length 0.99 |
| Deviation from the size rule against equivalent diameter, optic lobe types | ρ = −0.22; 95% CI −0.35 to −0.09 |
| Multi-output share against κ, optic lobe types | ρ = 0.92 |
| Types with a multi-output share below 0.05 at 0.25, 1 and 4 times the default *R*<sub>m</sub>, among the Dm types predicted to normalize by pooling and the further candidates of Seung (2024b), who noted that electrical compartmentalization could shorten the list | 4, 8, 11 of 11; 1, 15, 24 of 32 |
| AUC of κ minus AUC of cable length, all labeled units | −0.06 (95% CI −0.21 to 0.04) |
| Separation of the units with voltage recordings by κ at 0.25 and 4 times the default *R*<sub>m</sub> | AUC = 0.89 and 0.89 |

**Table S7.**
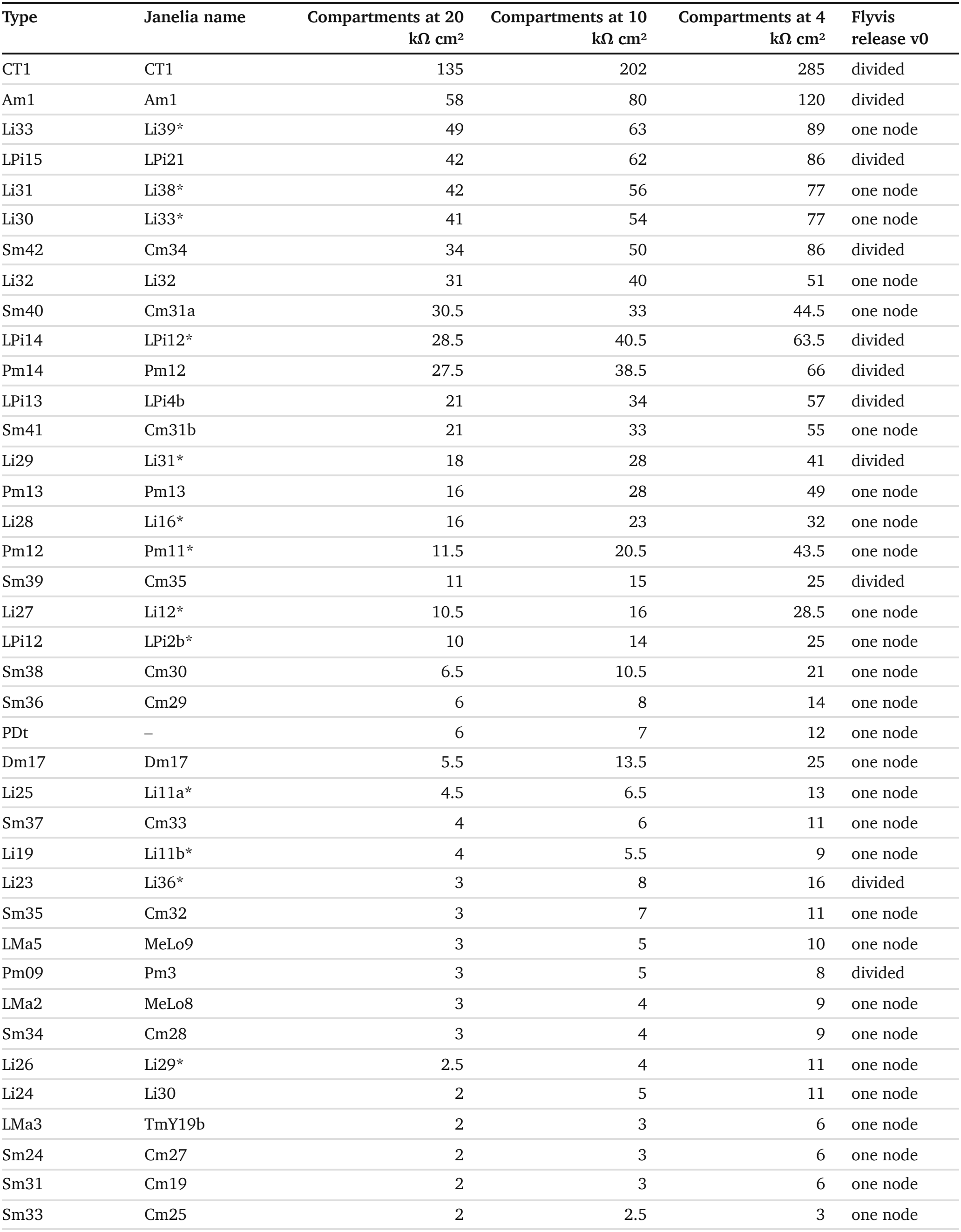
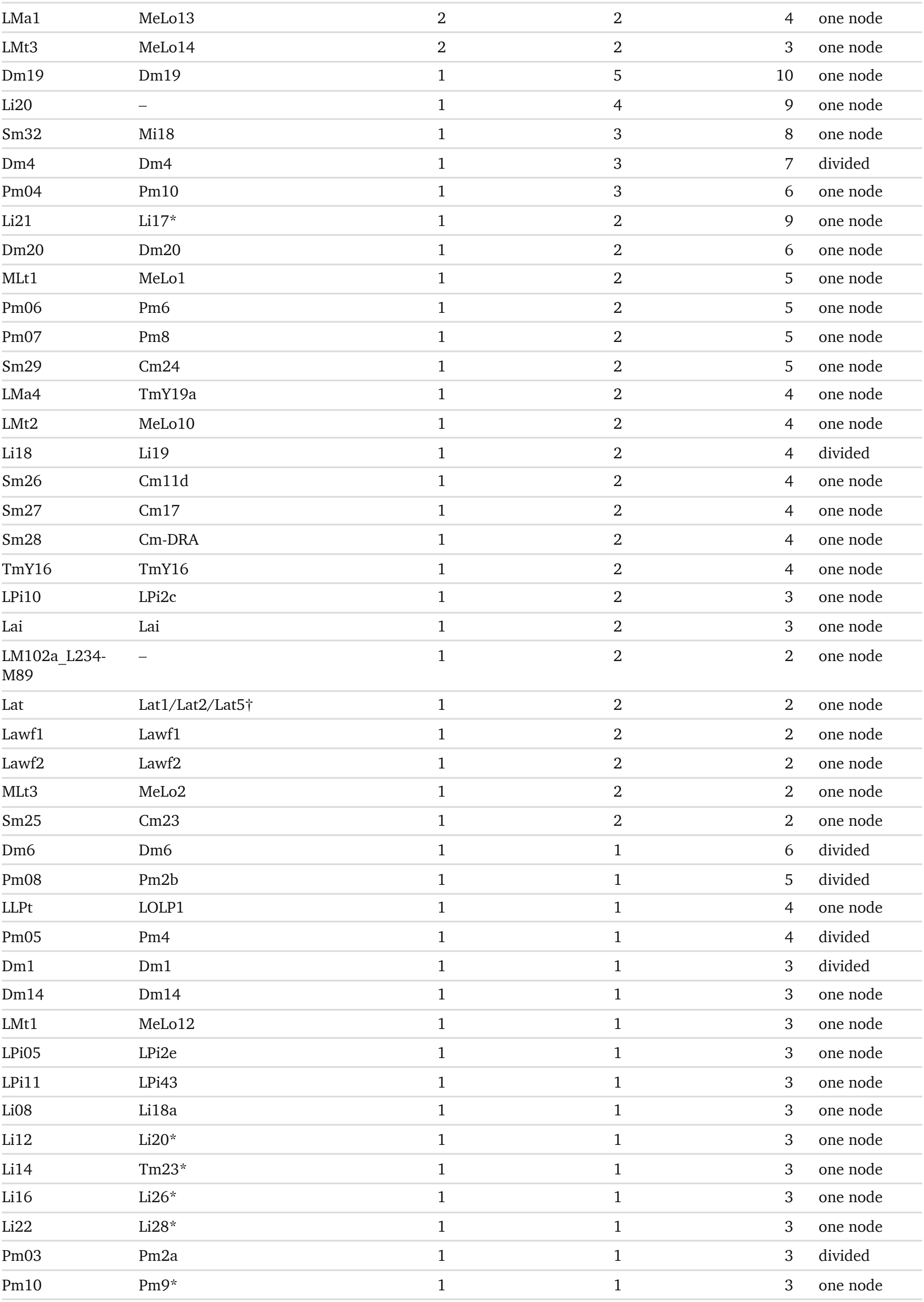
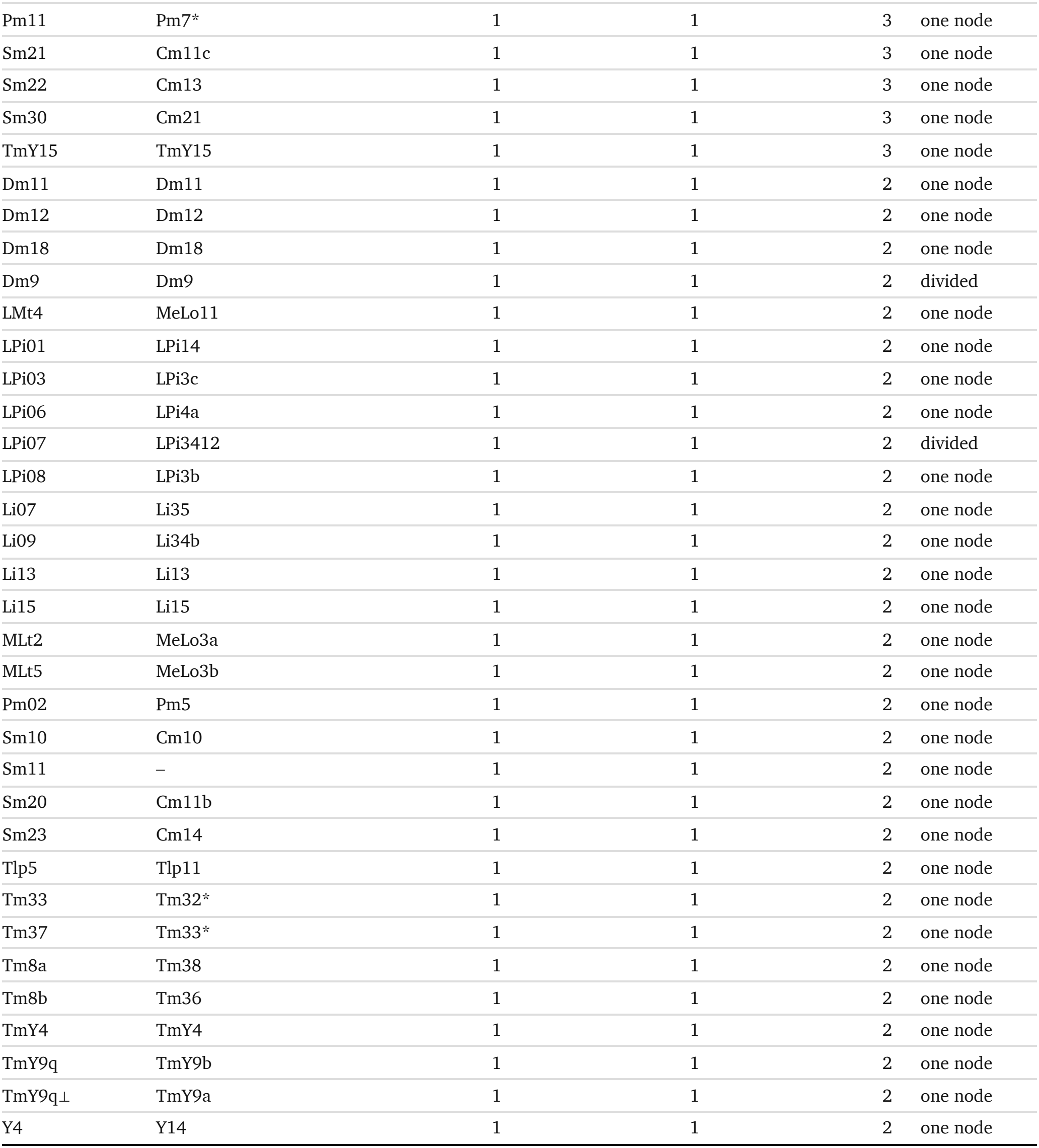
Cell types with more than one electrical compartment. The 118 cell types of the right optic lobe whose median cell has more than one compartment at one of the three membrane resistances. For each resistance, the median number of compartments of the measured cells of the type is given (threshold 1/e; Methods). Flyvis release v0: “divided” marks the 20 types that the release gives one node per column and neuropil (Stefanidi et al., in preparation), and “one node” marks all other types. Janelia names (Nern et al., 2025) from the name mapping of Codex; –, no counterpart; *, the FlyWire name is also the Janelia name of another type; †, several FlyWire types map to this Janelia type.

## Notes

https://github.com/murthylab/c18n

### Competing Interest Statement

The authors have declared no competing interest.

